# Progesterone receptor reprograms estrogen signaling in endometrial cancer through altered genomic binding

**DOI:** 10.64898/2026.12.04.771445

**Authors:** Craig M. Rush, Remae Mackamul, Noel Kitchen, Jeffery M. Vahrenkamp, Jacob T. Polaski, Christy R. Hagan, Kristina W. Thiel, Kathryn A. Maurer, Kimberly K. Leslie, Miles A. Pufall, Jason Gertz

## Abstract

Progesterone is effective at opposing estrogen-driven growth in endometrial cancer (EC); however, the molecular basis of progesterone receptor (PR) and estrogen receptor alpha (ER) antagonism remains poorly understood. In breast cancer, where progesterone and estrogen can act cooperatively, ER and PR work together through shared genomic binding sites. To determine how PR and ER influence each other’s actions in EC, we established Ishikawa and HCI-EC-23 cells with inducible PR expression. Treatment with progesterone reduced growth specifically in PR-expressing cells. The addition of progesterone to PR-expressing models attenuated estrogen-induced gene expression, while much of the progesterone-associated expression pattern remained unaffected by combined treatment. ER chromatin occupancy was altered at thousands of sites in the combination treatment compared to estrogen alone, with the majority of gained ER sites also occupied by PR. Reduced ER bound sites were found near estrogen-induced genes that lost their induction in the combination treatment, while gained ER sites were found near progesterone-induced genes that maintained expression in the combination treatment. In contrast to EC cells, T-47D breast cancer cells exhibited increased growth with progesterone treatment. T-47D cells showed similar relocalization of ER upon combination treatment, although there was more binding and transcriptional response overlap between estrogen-only and progesterone-only treated samples. PR bound sites differed substantially between cell-types, consistent with the opposite effects on growth. Overall, we found that similar molecular mechanisms underlie ER and PR joint activity in breast and EC cells, but with phenotypic and transcriptional cooperativity observed in breast cancer and antagonism found in EC.

## Introduction

The endometrium is highly sensitive to steroid hormones with 17β-estradiol (E2) driving epithelial proliferation through the actions of estrogen receptor alpha (ER) and progesterone (P4) promoting differentiation and counteracting E2-driven proliferation through the actions of progesterone receptor (PR) [1, 2]. Endometrioid endometrial cancers (EC) retain hormonal dependence with the majority of low-grade (FIGO grade 1-2) tumors expressing both ER and PR [3–6]. Consequently, the action of E2/ER unopposed by P4/PR is a major risk factor for EC in epidemiologic studies, occurring because of excess estrogenic activity, such as with obesity, or loss of P4 production due to anovulation [1, 4, 7–9]. The tumor suppressive action of P4 and PR [1, 8] has supported the use of progestin (synthetic progesterone) therapy in EC patients undergoing fertility-sparing management, but responses are variable [10–12]. While the phenotypic and clinical importance of E2 and P4 in the normal endometrium and EC has been recognized for decades, how P4/PR molecularly antagonizes E2/ER remains unresolved. Understanding these molecular interactions between ER and PR and how PR opposes E2 signaling may clarify the central roles of these hormonal pathways in EC and lead to improved hormone therapies.

Previous studies using patient-derived organoid models of the normal endometrium revealed that PR suppresses E2 transcriptional responses, despite largely overlapping ER and PR genomic occupancy and an unexpected lack of PR transcriptional activity in these models [13, 14]. La Greca and colleagues utilized the Ishikawa EC cell line, which we found to have non-detectable PR protein levels or PR activity as detailed in this study, to identify distinct transcriptional responses mediated by ER and PR that coincide with largely non-overlapping genomic binding of ER and PR [15]. Taken together with the hormonal regulation of the endometrium and EC, these studies support transcriptional and genomic interactions between ER and PR; however, ER and PR crosstalk remains unclear due to low model responsiveness to P4 treatment and differing use of independent or combination hormone treatments. Therefore, a complete picture of the gene regulatory relationship between ER and PR in EC remains unclear, including how PR activity influences ER occupancy during combined hormone treatment.

Studies in ER-positive breast cancer have found that PR activity alters the genomic binding of ER away from its typical sites and shifts it toward PR bound sites, which impacts the transcriptional response to combined hormone treatment [16–18]. However, the underlying molecular mechanisms of ER and PR crosstalk likely differ between breast cancer and EC. Menopausal hormone replacement therapy with combined progestin and estrogen has cancer type-specific risk profiles with increasing breast cancer risk and decreasing EC risk [19–22]. In addition, P4/progestins can both drive and suppress the growth of breast cancer models, while their action is growth suppressive in EC models [1, 8, 23, 24]. Cancer-specific steroid hormone receptor crosstalk has been observed previously. For example, ER and glucocorticoid receptor interaction dynamics differ between breast and endometrial cancers [25–28].

In order to study the molecular details of how ER and PR impact one another in EC, we generated EC models with inducible expression of PR. There are two major PR isoforms, PR-A and PR-B, that arise from the *PGR* gene [29]. PR-A and PR-B share the same DNA binding and ligand binding domains, but PR-B contains a unique N-terminal upstream sequence containing an additional transcriptional activation domain that makes PR-B the stronger transcriptional regulator of the two isoforms [30, 31]. Both PR-A and PR-B isoforms have been shown to suppress growth and promote apoptosis in EC models [32, 33]. Therefore, we created models with inducible expression of either PR-A or PR-B. We found that P4 treatment causes reduced growth in the inducible models and causes similar transcriptional responses between the PR-A and PR-B isoforms, with the PR-B isoform having expanded activity consistent with its observed enhanced transcriptional activity. We observed transcriptional antagonism between PR and ER, illustrated by suppressed E2 transcriptional responses when cells were treated with both E2 and P4, while P4 responses were largely unaffected with combination treatment. We also observed genomic antagonism between PR and ER, with ER relocating to PR bound sites when cells are treated with both E2 and P4, while PR bound sites are largely unaffected by combination treatment compared to P4 alone. The ER bound sites that were reduced upon combination treatment are nearby E2-induced genes that lose induction in the combination treatment, while gained ER bound sites appear to reinforce the P4-induction in the combination treatment. Finally, we examined the cancer type specificity of ER and PR interaction by investigating T-47D breast cancer cells where we identified much more similar E2 and P4 transcriptional responses compared to the EC models, despite a similar pattern of altered ER genomic binding upon PR activation. Taken together, our results indicate that PR molecularly antagonizes E2 signaling by affecting the genomic occupancy and gene regulatory actions of ER in EC cells.

## Methods

### Expression vector generation

Initial expression vectors expressing PR-A (pcDNA3-hPR-A, Addgene, 89119) and PR-B (pcDNA3-PRB, Addgene, 89130) were gifts from Elizabeth Wilson [34]. pcDNA3-PRB was modified to remove the initiator methionine for PR-A by introducing a p.Met165Ile mutation into the cDNA sequence using site-directed mutagenesis (NEB, E0554S) with the primers indicated in **Supplemental Table S1** according to the manufacturer’s instructions. Correct introduction of the p.Met165Ile mutation was confirmed by Sanger sequencing. The PR-A and PR-B (p.Met165Ile) cDNA sequences were subcloned into pLenti-puro T-REx Tet-inducible via TetR lentiviral backbone (Addgene, 39481-DNA.cg, a gift from Ie-Ming Shih [35]) allowing for doxycycline-mediated inducibility of PR-A and PR-B expression. Assembly into EcoRI and XbaI digested pLenti-puro was performed using the NEBuilder HiFi DNA Assembly Mastermix (NEB, E2621S) with primers indicated in **Supplemental Table S1** used to amplify PR-A and PR-B cDNA out of the pcDNA3 parental vectors. Initial PCR for full length cDNA amplicons of PR-A and PR-B was performed with Phusion polymerase using PhusionGC buffer (NEB, M0530S) with a final 3% DMSO concentration and purified by gel extraction using the QIAquick Gel Extraction kit (Qiagen, 28704). Correct assembly and verification of in-frame insertion with the C-terminal V5 tag, present in pLenti-puro, was confirmed by Sanger sequencing. Lentiviral transfer plasmids were maintained in STBL3 *E. coli* (Thermo Fisher Scientific, C737303). Lentiviral particles were generated using the University of Utah Drug Discovery core with pCMV-VSV-G (Addgene, 8454, a gift from Bob Weinberg [36]) pseudotyping and psPAX2 (Addgene, 12260, a gift from Didier Trono) packaging plasmids.

### Cell culture

Ishikawa endometrial cancer cells were obtained from MilliporeSigma, T-47D breast cancer cells were obtained from ATCC, and HCI-EC-23 endometrial cancer cells were developed by us as previously described [37]. Ishikawa, HCI-EC-23, and T-47D cell lines were grown and maintained in RPMI 1640 (Thermo Fisher Scientific, 11875119) supplemented with 10% fetal bovine serum (Thermo Fisher Scientific, 26140079) and 1% penicillin-streptomycin (Thermo Fisher Scientific, 15140163). Hormone-deprived media was used for assays as indicated in the methods and consisted of phenol red-free RPMI1640 (Thermo Fisher Scientific, 11835055) supplemented with 10% charcoal-stripped fetal bovine serum (MilliporeSigma, F6765) and 1% penicillin-streptomycin (Thermo Fisher Scientific, 15140163). Hormone treatments were performed with E2 (MilliporeSigma, E2758) and P4 (MilliporeSigma, P3972) dissolved in DMSO (Fisher Scientific, BP231-100) with DMSO alone used as a vehicle control treatment. All cells were cultured at 37°C in 5% CO_2_. Cells routinely tested negative for mycoplasma throughout the course of the study by PCR [38] using pooled primers as listed in **Supplemental Table S1**.

### Creation of TetR-expressing and doxycycline-inducible LacZ, PR-A, and PR-B cells

The doxycycline-inducible system was constructed by first transducing Ishikawa or HCI-EC-23 cells with tet repressor (TetR) lentiviral construct (GenTarget, LVP459-RB-PBS) at a multiplicity of infection (MOI) of 0.3 in regular media containing 8 µg/mL polybrene. Successful transductants were selected using 10 µg/mL blasticidin S (Thermo Fisher Scientific, A1113903). Monoclonal TetR-expressing lines were isolated by limiting dilution plating and maintained in 10 µg/mL blasticidin S. Monoclonal TetR-expressing Ishikawa and HCI-EC-23 lines were then transduced with CMV-driven tet operator (TetO)-controlled LacZ (control, Addgene 39477, pLentiPuro-LacZ, c-terminal V5 tag, a gift from Ie-Ming Shih [35]), PR-A (pLentiPuro-PRA, c-terminal V5 tag, described above), or PR-B (pLentiPuro-PRB, c-terminal V5 tag, described above) constructs at a MOI of 0.3 in regular growth media containing 8 µg/mL polybrene. Mass populations were selected and maintained in growth media containing 1 µg/mL puromycin and 10 µg/mL blasticidin S. Doxycycline inducibility was determined by growing Ishikawa or HCI-EC-23 LacZ, PR-A, or PR-B cells in regular growth media with 10 µg/mL blasticidin S and 1 µg/mL puromycin. Cells were then treated with 1 µg/mL doxycycline hyclate (MilliporeSigma, D9891-5G) for 24 or 48 hours prior to harvest for western blot. T-47D cells were grown similarly, but without selection, in regular growth media, harvested for western blotting, and used as a positive control for PR expression.

### Transient transfection of PR-A and PR-B constructs

Wildtype Ishikawa and HCI-EC-23 cells were grown in regular growth media and plated at 25% confluence in 6-well plates. Cells were transfected with indicated masses of pcDNA3-hPR-A, pcDNA3-PRB or p.Met165Ile pcDNA3-PRB using FuGENE HD transfection reagent (Promega, E2312) at a 4.5:1 transfection reagent to plasmid ratio, with carrier DNA (Promega, E4881) used to normalize transfection to 2 µg DNA per well. Cells were grown for 24 or 48 hours post transfection and harvested for western blot. T-47D cells were grown under similar conditions without transfection as a positive control for PR expression.

### Western blotting

Cells were washed with PBS, trypsinized, quenched with media, and centrifuged at 200xg for 5 minutes to pellet cells. Cell pellets were washed with ice-cold PBS, centrifuged at 200xg for 5 minutes, PBS aspirated, and kept on ice. Cell pellets were lysed with 3-5x packed cell volume of RIPA buffer (1x PBS, 1% NP-40, 0.5% sodium deoxycholate, 0.1% SDS) supplemented with protease and phosphatase inhibitors (Thermo Fisher Scientific, A32959). Cells were lysed on ice for 30 minutes with periodic vortexing every 10 minutes. Lysates were cleared by centrifugation at 12,000xg for 15 minutes at 4°C. The cleared supernatant was kept on ice and protein was quantified using the Qubit Protein Assay kit (Thermo Fisher Scientific, Q33212) and measured on the Qubit 2.0 Fluorometer (Thermo Fisher Scientific, Q32866). MagicMark XP western protein standard (Life Technologies, LC5602) or Li-COR chameleon duo pre-stained protein ladder (Li-COR, 928-60000) along with 25-50 µg of protein (dependent on experiment) were combined with loading buffer (Thermo Fisher Scientific, NP0007) and loaded onto a 4%-12% Bis-Tris gel (Thermo Fisher Scientific, NP0336BOX) and run at 150 V in 1x MOPS SDS running buffer (Thermo Fisher Scientific, NP0001). Protein was then transferred from the gel onto a polyvinylidene difluoride (PVDF) membrane (Thermo Fisher Scientific, IB24002) using the iBlot 2 dry blotting system (Thermo Fisher Scientific, IB21001). The PVDF membrane was blocked in Intercept TBS blocking buffer (Li-COR, 927-60001) for 1 hour at room temperature. Blots were then probed with mouse anti-PR antibodies (Thermo Fisher Scientific, MA1-410), rabbit anti-PR (Cell Signaling Technologies, 8757S), or mouse anti-GAPDH (Abcam, ab8245) at 1:1,000 dilutions in Intercept TBS blocking buffer with 0.1% Tween-20 overnight at 4°C. Blots were washed 3x for 10 minutes with 1x TBS-T (1x TBS, 0.1% Tween-20). Blots were then probed with HRP-conjugated (goat anti-mouse HRP conjugate, Thermo Fisher Scientific 32430) or fluorescent (IRDye 800CW donkey anti-rabbit, Li-COR, 926-32213 and IRDye 680RD donkey anti-mouse, Li-COR, 926-68072) secondary antibodies at 1:10,000 dilution in Intercept TBS blocking buffer with 0.1% Tween-20 for 1 hour at room temperature. Chemiluminescence was performed for HRP-conjugated secondary antibodies using SuperSignal West Femto Maximum Sensitivity Substrate (Thermo Fisher Scientific, 34095) and chemiluminescent signal was detected using the Azure 600 imaging system (Azure Biosystems, AZI600-01). Fluorescence signal from near-infrared fluorescent-dye conjugated antibodies was then detected using the Azure 600 imaging system or Li-COR Odyssey imaging systems with the 800CW and 680RD channels. Western blot images were analyzed using Image Studio Lite software (Li-COR).

### Estrogen response element and progesterone response element luciferase reporter assay

The pGL4.23 (Promega, E8411) plasmid was used to express firefly luciferase and contains only a multiple cloning site and minimal promoter upstream of firefly luciferase. DNA fragments containing 4x tandem estrogen response element (ERE) or progesterone response element (PRE) sequences were cloned into the pGL4.23 backbone that had been digested with KpnI and HindIII restriction enzymes. Individual single-stranded DNA oligonucleotides were purchased from IDT with compatible restriction site overhangs were annealed to form double-stranded DNA, ligated into the pGL4.23 KpnI-HindIII backbone and transformed into Top10 chemically competent *E. coli* (Life Technologies, C404003). Transformed bacteria were selected on ampicillin-containing LB agar plates. Successful integration was confirmed by Sanger sequencing of miniprepped plasmid DNA. The sequences for the 4x ERE and 4x PRE oligos and sanger sequencing primers are provided in **Supplemental Table S1**.

HCI-EC-23 and Ishikawa cells were grown in hormone-deprived media for 3 days prior to plating at 15,000 cells per well in a 96-well plate in hormone-deprived media. One day after plating, cells were induced with 1 µg/mL doxycycline and transfected, according to the manufacturer’s protocol, with the above-described 4xERE- or 4xPRE-driven pGL4.23 firefly luciferase plasmid and the constitutive CMV promoter driven pGL4.75 *Renilla* luciferase plasmid (Promega, E6931) at a 95ng:5ng ratio using FuGENE HD transfection reagent (Promega, E2312) with a 4.5:1 ratio of transfection reagent to DNA. One day post-transfection, media was changed and cells were treated with either DMSO or indicated concentrations of E2 or P4 in hormone-deprived media. Twenty-four hours post-treatment, luciferase activity was measured using the Dual-Luciferase Reporter assay system (Promega, E1960) on a PerkinElmer EnVision XCite multilabel plate reader. All experiments were performed in biologic replicates with individual replicate numbers indicated. Firefly luciferase activity was normalized to *Renilla* luciferase activity, and the fold change was then calculated relative to the respective DMSO control. Statistical significance was determined by Tukey’s multiple comparisons test.

### Immunofluorescence

Ishikawa and HCI-EC-23 cells were cultured in hormone-deprived media for 72 hours prior to plating for immunofluorescence experiments. Cells were plated at 75,000 cells (Ishikawa) or 100,000 cells (HCI-EC-23) per well in Ibidi 2-well μ-slide (Ibidi, 80286) chamber slides. The following day, cells were pre-treated with 1 µg/mL doxycycline for 24 hours prior to hormone treatments. Cells were then treated with indicated hormone treatments for 1 hour. Cells were washed once with PBS and then fixed in 3.7% formaldehyde in PBS (MilliporeSigma, 252549) for 10 minutes at room temperature. Cells were washed three times with PBS and then permeabilized using 0.1% Triton X-100 (MilliporeSigma, T8787-100ML) in PBS (Thermo Fisher Scientific, 10010072) for 10 minutes at room temperature, followed by three additional PBS washes. Cells were then blocked for 30 minutes at room temperature in a blocking buffer containing 0.15 mM BSA (MilliporeSigma, A9418-50G), 300 mM glycine, and 0.1% v/v Tween-20 (Bio-Rad, 1610781) in PBS. Primary antibody, rabbit anti-PR (Cell Signaling Technologies, 8757S, epitope near Tyr541 recognizing both PR-A and PR-B isoforms), was diluted 1:1,000 in dilution buffer containing 0.15 mM BSA (MilliporeSigma, A9418-50G) and 0.1% v/v Tween-20 (Bio-Rad, 1610781) in PBS and incubated on cells for 1 hour at room temperature or overnight at 4°C, followed by three 5-minute washes with PBS. Secondary antibody, goat anti-Rabbit Alexa Fluor 488 (Thermo Fisher Scientific, A-11008), was diluted 1:500 in dilution buffer and incubated on cells for 1 hour at room temperature in the dark followed by three 5-minute washes with PBS. Counterstaining was performed with 1X 633-phalloidin conjugate for 1 hour followed by three 5-minute washes with PBS followed by brief a 1-minute incubation with DAPI (2 µg/mL, Thermo Fisher Scientific, 62248). Chamber slides were stored in mounting media (Ibidi, 50001) diluted 1:1 with PBS. Confocal imaging was performed using a Leica SP8 confocal microscope. Images were pseudocolored and exported using QuPath [39] and Fiji [40]. Nuclear-cytoplasmic quantification of PR was performed on 13×13 stitched tiles using QuPath native cell detection based on DAPI signal with a 5 µm expansion that was used to sample cytoplasmic signal. Cell detection parameters were: detection channel (channel 1, DAPI), requested pixel size (0.4 µm), background radius (0 µm – Ishikawa; 70 µm – HCI-EC-23), opening by reconstruction (checked), median filter radius (0 µm), sigma (3 µm), minimum area (50 – Ishikawa; 35 – HCI-EC-23), maximum area (1000 – Ishikawa, 500 HCI-EC-23), threshold intensity (50), split by shape (checked), cell expansion (5 µm), include cell nucleus (checked), and smooth boundaries (unchecked). Nuclear signal was defined as nucleus 488 mean intensity multiplied by nucleus area and whole cell signal as cell 488 mean intensity multiplied by cell area. Percent nuclear signal was defined as nuclear signal divided by cell signal and then multiplied by 100. Wilcoxon rank-sum test was used to test for significant differences in nuclear PR between hormone conditions.

### Cell proliferation assays

Ishikawa and HCI-EC-23 cells were cultured in regular growth media containing 10 µg/mL blasticidin S and 1 µg/mL puromycin prior to plating. Ishikawa and HCI-EC-23 cells were plated into 96-well plates at 5,000 cells/well for Ishikawa and 7,500 cells/well for HCI-EC-23 in regular growth media supplemented with 10 µg/mL blasticidin S, 0.1 µg/mL puromycin, 1 µg/mL doxycycline hyclate, and 10 nM E2. 24 hours after treatment with doxycycline and 10 nM E2, media was changed to add the indicated concentrations of P4 or vehicle and immediately transferred to an IncuCyte Zoom instrument for whole-well confluence measurements. Cell proliferation was monitored via time-lapse image acquisition every 2 hours for up to 120 hours. For Ishikawa and HCI-EC-23, confluence measurements were normalized to cell density at the 24-hour timepoint. The log_2_ values of each normalized confluency measurement were then calculated, and the first 36 hours (after normalization) of each growth curve were plotted as Log_2_ growth. For each well, growth rate was determined using linear regression with growth rate being the slope of the best-fit line. Normalized growth rate was determined by dividing the growth rate of each well by the mean of all cell line matched DMSO well growth rates. Log_2_-transformed growth plots were analyzed using an ordinary least-squares linear regression model with elapsed time, treatment condition, and their interaction as predictors (Model: Log_2_Growth ∼ Elapsed Time * progesterone_dose). DMSO was specified as the reference condition. Time-by-treatment interaction terms tested whether the linear rate of change in log_2_ growth differed for each progesterone concentration relative to DMSO. Significance was determined using two-sided t-tests of the regression coefficients. Statistical significance for changes in normalized growth rate was determined using two-sided t-tests for each progesterone concentration relative to DMSO.

T-47D cells were plated into 96-well plates at 12,000 cells/well in regular growth media containing 10 nM E2. 24 hours after treatment with 10 nM E2, media was changed to add the indicated concentrations of P4 or vehicle and immediately transferred to an IncuCyte Zoom instrument for whole-well confluence measurements, as above. Log_2_ growth and normalized growth rates for T-47D were calculated by first normalizing confluency measurements to cell density at the 0-hour timepoint. Subsequent analysis steps of normalized log_2_ confluency and determination of normalized growth rates were performed as described for Ishikawa and HCI-EC-23 cell lines.

### RNA-seq

Cell lines were cultured in hormone-deprived media for five days and then induced with 10 nM E2, 100 nM P4, combination 10 nM E2 + 100 nM P4, or DMSO (vehicle) for eight hours. Inducible PR cell lines were induced with 1 µg/mL doxycycline hyclate (MilliporeSigma, D9891) for the 24 hours preceding hormone inductions, with doxycycline induction continuing through the hormone treatment. RNA was harvested by washing cells with PBS and lysing cells with buffer RLT plus (Qiagen, 1053393) supplemented with 1% beta-mercaptoethanol (MilliporeSigma, M3148). RNA was purified using the Zymo Quick-RNA Miniprep kit (Zymo Research, R1055). RNA-seq libraries were generated using the KAPA Stranded mRNA HyperPrep kit (Roche, KK8580/08098115702) using 500 ng of RNA for the Inducible-PR Ishikawa and HCI-EC-23 cell lines. RNA-seq libraries for the T-47D cell line were generated using the NEBNext Ultra II Directional RNA Library Prep (NEB, E7760L) with Poly(A) mRNA Isolation module (NEB, E7490). RNA-seq libraries were pooled and sequenced on the Illumina NovaSeq X. Two replicates were sequenced for each condition. Sequencing reads were trimmed to remove 100 nt from the 3’ end, resulting in 50 nt reads, and were aligned to the hg38 build of the human genome using HISAT2 [41]. SAMtools [42] was used to convert SAM files to BAM files. Genes were defined by the University of California Santa Cruz (UCSC) Known Genes and reads mapped to known genes were assigned with featureCounts [43]. Within each cell line, read counts were normalized and analyzed for differential expression via the DESeq2 [44] package in R [45]. Gene set enrichment analysis [46] was run with the MSigDB v2022.1 [46] Hallmark gene sets using the DESeq2 signed Wald statistics as the ranking metric for each within line hormone vs DMSO treatment with the FGSEA R package [47] with the following parameters: minSize = 15, maxSize = 1000.

Single hormone responses were determined within each Ishikawa or HCI-EC-23 inducible line or T-47D separately using a DESeq2 design of ∼Treatment with comparison to each line’s DMSO treatment. Normalized counts used in heatmaps (represented as z-scores) and bar charts of normalized expression were obtained by using DESeq2 on a sample matrix that included the LacZ, PR-A, and PR-B samples for Ishikawa or HCI-EC-23, or all treatments of T-47D. E2-specific or P4-specific upregulated genes in the Ishikawa PR-B expressing cells were defined as genes specifically identified as upregulated (FDR < 0.05, Log_2_ fold change > 0) in the E2 vs DMSO comparison (or P4 vs DMSO comparison) that were not significantly (FDR > 0.05) regulated in either direction by the other single hormone treatment. Classification of E2-specific upregulated genes as either maintained or lost in combination E2+P4 treatment was performed by directly comparing E2+P4 vs E2 treatment with DESeq2 in Ishikawa PR-B expressing cells, with lost genes defined as those with a FDR < 0.05 and Log_2_ fold change < 0 (decreased in E2+P4 compared to E2 alone). The same was performed for P4-specific upregulated genes using E2+P4 vs P4 with an added category of enhanced genes with significantly higher expression in the E2+P4 combined treatment. The E2-upregulated genes in T-47D were classified as E2-specific upregulated if the gene was not significantly regulated by P4 treatment, while discordant genes were significantly E2-upregulated and P4-downregulated. For upregulated genes shared by both independent E2 and P4 treatments, genes were further subclassified based on statistically significant (FDR < 0.05) differences in an E2 vs P4 DESeq2 contrast, with significant genes with a Log_2_ fold change > 0 being classified as stronger in E2, a Log_2_ fold change < 0 being classified as stronger in P4, and an FDR > 0.05 being classified as shared with no significant difference between E2 and P4 treatments.

An isoform-by-treatment analysis was performed using DESeq2 to identify genes with statistically differing responses to P4 by the PR-A or PR-B isoforms in Ishikawa or HCI-EC-23, assessed separately. Samples treated with DMSO or P4 alone were analyzed using a DESeq2 interaction term, ∼ isoform * Treatment, using PR-A and DMSO as reference levels. The interaction coefficient represented the difference between the PR-B and PR-A P4 vs DMSO log_2_ fold changes. Genes with a significant (FDR < 0.05) interaction were then classified as having larger estimated response magnitudes in PR-A or PR-B based on their P4 vs DMSO log_2_ fold change magnitudes.

### ChIP-seq

Ishikawa PR-B and T-47D cells were grown in hormone-deprived media for 5 days prior to harvest, with each ChIP replicate coming from independent 15-cm dishes. Ishikawa cells were induced with 1 µg/mL doxycycline hyclate (MilliporeSigma, D9891) for 24 hours prior to hormone treatment, with doxycycline induction continuing throughout the hormone treatment. Cells were treated with 10 nM E2, 100 nM P4, or the combination of 10 nM E2 + 100 nM P4 for 1 hour. Cells were then fixed using 1% formaldehyde (MilliporeSigma, 252549) for 10 minutes at room temperature to cross-link DNA and proteins. Cross-linking was stopped by addition of 5M tris pH 8.0 (Teknova, T5581) to a final concentration of 750 mM. Cells were then washed with cold PBS and harvested via scraping in cold PBS and stored at -80°C until use. Chromatin immunoprecipitation was performed, as previously described [48], using antibodies conjugated to 2 mg magnetic Protein G DynaBeads (Thermo Fisher Scientific, 10004D). Antibodies used were anti-ERα (5 μg, Abcam, AB3575) antibody for ER ChIPs and anti-V5 (5 μg, Thermo Fisher Scientific, R960-25) or anti-PR (1 μg, Cell Signaling Technologies, 8757) antibodies for PR ChIPs in inducible Ishikawa PR-B cells or T-47D cells, respectively. ChIP-seq libraries were prepared using the NEBNext Ultra II DNA Library Prep kit (NEB, E7634L) and sequenced on an Illumina NovaSeq X. Sequencing reads were trimmed to remove 100 nt from the 3’ end, resulting in 50 nt reads, and were aligned to the hg38 build of the human genome using Bowtie [49] using parameters: -m 1 -t –best -q -S -I 32 -e 80 -n 2. MACS2 [50] was used to call peaks with a P-value cutoff of 1×10^-10^ and mfold parameter between 15 and 100. Input control libraries from each cell line were used as controls for each ChIP-seq experiment. BAM files for individual samples that were sequenced across different sequencing lanes were combined after alignment using SAMtools merge, and then processed further as described above. All ChIP-seq experiments were performed in biologic duplicates.

The DiffBind [51] R package was used to identify differentially bound regions based on hormone treatment with an FDR cutoff of 0.05. DiffBind parameters were DBA_DESEQ2, DBA_NORM_LIB, DBA_LIBSIZE_PEAKREADS, background=FALSE, while using both blacklist=TRUE (for hg38) and greylist=TRUE (using the same input sample as used for the MACS2 calls). DiffBind also calculated normalization factors based on reads within peaks that were used to create normalized BigWig files, which were also averaged between replicates, using deepTools [52] bamCoverage with the parameters: -bs 10 --normalizeUsing CPM --smoothlength 30 -e and --scaleFactor with the normalization factors. Heatmaps of ChIP-seq signal were made with deepTools using the normalized and replicate-averaged BigWig files.

Identification of ERE or PRE motifs in the DiffBind identified ER or PR bound site classes was performed using the Centrimo function of MEME-ChIP, a component of the Meme Suite [53]. MEME-ChIP was run on peak-centered 500 bp windows using the HOCOMOCO V12 CORE [54] motif database with the following parameters: -ccut 200 -minw 6 -maxw 20 -meme-nmotifs 10 -meme-p -meme-brief 100000 -meme-mod zoops. SPAMO, part of the Meme Suite, was used to search for hybrid ERE-PRE motifs with 3bp spacing in the different ER bound site classes, using either the half-site ERE (ESR1.H12CORE.1.P.B) or half-site PRE (PRGR.H12CORE.1.P.B) as seed motifs in centered 500 bp windows (described above). The relative affinity of EREs and PREs in DiffBind identified ER or PR bound site classes were estimated using PATSER [55] with reference full-site ERE (ESR1.H12CORE.0.P.B) and PRE (PRGR.H12CORE.0.P.B) position frequency matrices from HOCOMOCO. Relative affinity is normalized to the maximum PATSER affinity for each motif by subtraction, such that the strongest affinity is 0. The Integrative Genomics Viewer (IGV) [56] was used to obtain browser tracks of ER and PR binding using the normalized BigWig files.

Overlap of DiffBind identified ER bound classes with PR bound sites was performed by overlapping the identified regions from each ER bound class with all DiffBind identified PR bound sites (P4 and E2+P4 treatments). The overlap of DiffBind identified E2+P4 gained PR bound sites with E2-ER bound or E2+P4 bound ER sites was performed by overlapping the DiffBind identified PR E2+P4 gained sites with the union of sites identified at the stringent MACS2 P-value cutoff (described above) in the two E2-ER ChIP-seq replicates or the two E2+P4-ER ChIP-seq replicates, separately. The overlaps between E2-ER and P4-PR bound sites within Ishikawa and T-47D cells and the overlaps of E2-ER, E2+P4-ER, or P4-PR bound sites between Ishikawa and T-47D cells was performed using the union of each line’s ChIP-seq replicates as identified using the stringent MACS2 P-value cutoff (described above). The union of individual hormone-by-factor ChIP-seq replicates were identified using the bedtools [57] merge function. Overlaps were identified using the bedtools intersect function with a minimum 1bp overlap.

Differential motif enrichment was performed on the 200 bp centered windows for the non-overlapping P4-PR bound sites between Ishikawa PR-B and T-47D using the monaLisa [58] R package. Each cell line was tested as the foreground against the other line using monaLisa’s calcBinnedMotifEnrR function with the following parameters: background=”otherBins”, test=”fisher”, and maxKmerSize=3. This function also weighted background sequences to reduce differences in GC content and mono-, di-, and trinucleotide composition. Motifs were assigned clusters based on HOCOMOCO v12 motif clusters in order to reduce redundant motif presentation. The highest ranked (by -log_10_ adjusted P-value) motif from each unrepresented cluster was retained for presentation in the heatmap until a maximum of ten distinct, significant PWMs/motifs (adjusted P-value < 0.05 and positive Log_2_ enrichment) were selected for each line’s foreground analysis. Eligible PWMs/motifs were also limited to those with >= 100 weighted foreground sequences containing the motif to minimize inclusion of infrequent motifs. The Log_2_ enrichment and adjusted P-values for the highest-ranked eligible motif within each selected cluster along with its PWM logo are shown for each foreground analysis in the heatmap. Five steroid hormone receptor related motif clusters (containing 39 PWMs) were excluded from the heatmap described above but are shown in a separate heatmap with representative members being the full and half ERE and PRE motifs along with the ANDR.H12CORE.2.P.B motif.

### ER relocation regulatory impact

Regulatory potential for all genes assayed in our RNA-seq experiments was determined for each set of ChIP-seq peaks using Cistrome beta minus [59, 60], where gene isoform-level data were summarized at the gene-level using the regulatory score maximum across all of a gene’s isoforms. Cistrome beta utilizes a regulatory potential for any given gene as the sum of nearby binding sites (within 100 kb of the TSS) weighted by distance between each site and the TSS. The regulatory potential formula is reproduced here: 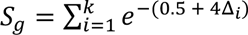, where *S_g_* is the regulatory potential for a given gene, *k* is the number of binding sites within 100 kb of the TSS for *S_g_*, and Δ*i* is the distance between the site and the TSS in 100kb units. For illustrative purposes, a gene with 5 peaks at approximately 30 kb from the TSS will have a regulatory potential of ∼1. Associations between regulatory score of different ER bound site classes and ability to predict estrogen-specific upregulated gene retention or loss with E2+P4 treatment utilized a logistic regression, using R glm(), to model probability, *p*, of an estrogen-responsive gene to be statistically reduced upon E2+P4 treatment:

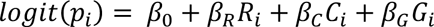

Where, *p_i_* is the probability that gene *i* is lost and *R_i_*, *C_i_*, and *G_i_* are the corresponding regulatory potential scores for gene *i* for reduced, constant, and gained ER sites, respectively. The β coefficients were exponentiated to obtain adjusted odds ratios (ORs) for each +1 unit in regulatory potential. 95% Wald confidence intervals were used to quantify uncertainty for each coefficient/OR. We also calculated a regulatory balance score for a gene as being *G_i_* − *R_i_* to identify the balance of regulatory potential between gained and reduced sites for a gene *i*. The regulatory potential balance for ER bound site classes was calculated for E2-specific and P4-specific upregulated genes in Ishikawa PR-B. Significance for changes in ER regulatory potential balance for E2-specific and P4-specific upregulated genes was determined using the Kruskal-Wallis test with Dunn’s pairwise tests.

### Data access

Raw and processed sequencing data for RNA-seq and ChIP-seq experiments generated in this study are available under the NCBI Gene Expression Omnibus (GEO; http://www.ncbi.nlm.nih.gov/geo/) accession numbers: GSE356015 (RNA-seq), GSE355991 (Ishikawa PR-B ChIP-seq), and GSE347829 (T-47D ChIP-seq).

## Results

### Endometrial cancer models exhibit inducible PR activity and growth suppression

Since we have been unable to detect PR protein in estrogen-responsive EC models, we first generated human EC cell line models with inducible expression of either PR isoform, PR-A or PR-B. To do this, we generated polyclonal populations of the ER+ EC cell lines Ishikawa and HCI-EC-23 that express C-terminal V5-tagged PR-A, PR-B, or the control protein LacZ in a doxycycline-inducible manner. The PR-A construct lacks the upstream sequence unique to PR-B, whereas the PR-B construct carries a methionine to isoleucine substitution at residue 165 in PR-B (p.Met165Ile) that was required to prevent initiation of PR-A from the PR-B coding sequence (**Supplemental Figure S1A**). Western blots showed the expected isoform bands and similar levels within a parental cell line after 24 and 48 hours of doxycycline exposure, with no detection of PR in the LacZ controls (**Figure 1A**). Expression of PR in the engineered EC lines at 24 hours after doxycycline induction was below the signal observed in the T-47D breast cancer line (∼15% and ∼5% of total T-47D PR levels for Ishikawa and HCI-EC-23, respectively), which has high levels of PR expression driven by copy number amplification [61]. We confirmed the transcriptional activity of exogenous PR-A and PR-B using progesterone response element (PRE) driven luciferase assays. In both Ishikawa (**Figure 1B)** and HCI-EC-23 (**Supplemental Figure S1B**), PR-B showed robust induction of PRE-driven luciferase, while Ishikawa PR-A activated the construct to a lesser extent, consistent with PR-B containing an additional transcriptional activation domain [30]. PRE activation in HCI-EC-23 PR-A and PR-B expressing cells was notably lower than that of the Ishikawa lines, which correlates with lower PR expression in the HCI-EC-23 models. We validated subcellular localization of PR in Ishikawa (**Figure 1C**) and HCI-EC-23 cells (**Supplemental Figure S1C-E**) using immunofluorescence. We found that PR-B is localized in the nuclear and cytoplasmic compartments in the absence of P4 (DMSO or E2 alone) but is shifted largely to the nucleus when P4 is present, either alone or in combination with E2. PR-A, however, is broadly localized to the nucleus regardless of hormonal treatment. This localization pattern for both isoforms is consistent with previous reports [62, 63], indicating our V5-tagged models are reflecting the behavior of endogenous PR.

**Figure 1.**
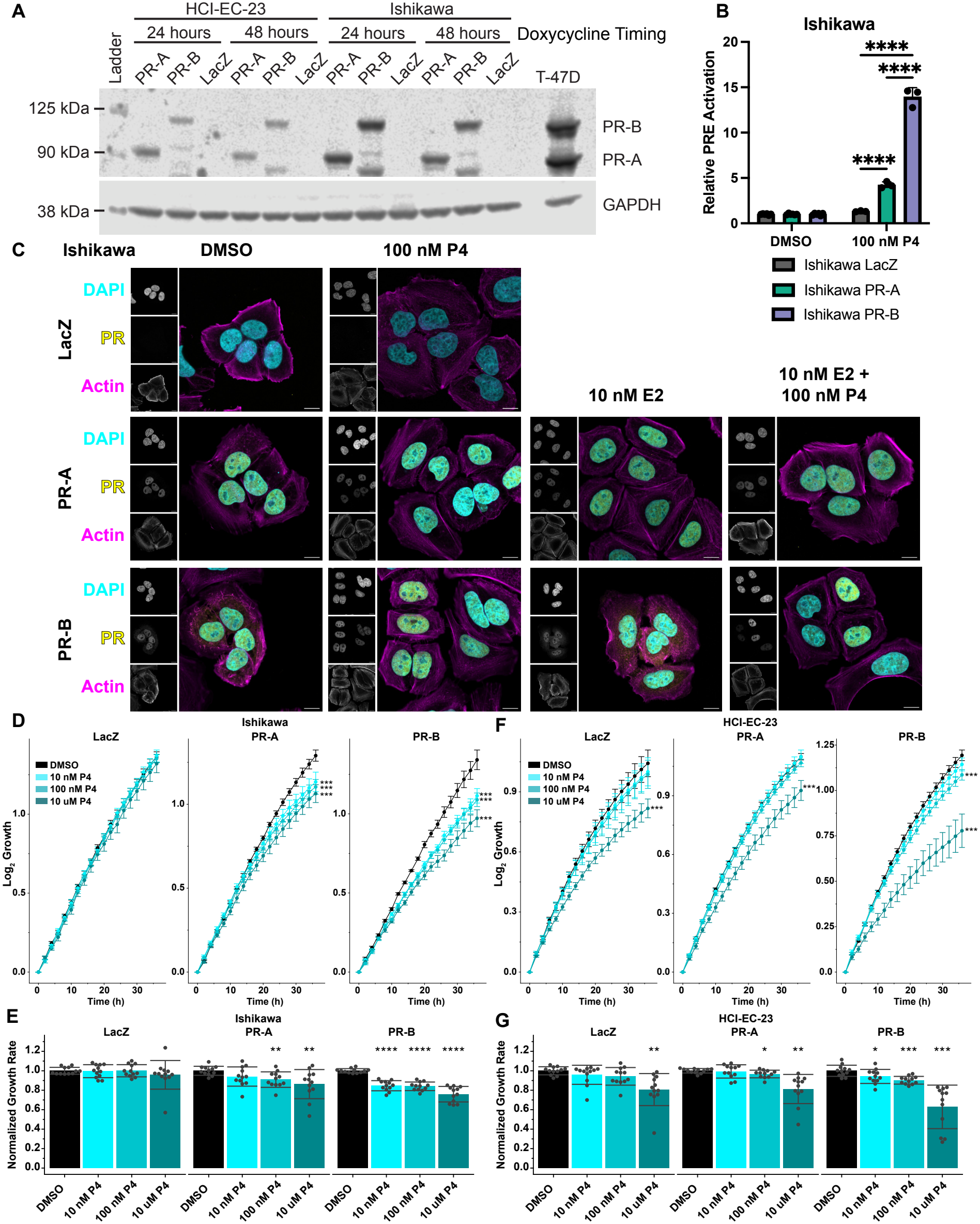
Doxycycline-inducible PR exhibits transcriptional activity, localization, and growth suppression. **A.** Western blot demonstrates doxycycline-inducible PR-A or PR-B expression in HCI-EC-23 and Ishikawa models at levels lower than those in T-47D cells. PR expression is undetectable in the LacZ controls. **B.** Bar plots of progesterone response element (PRE) assays after treatment with DMSO or P4 are shown. Points represent individual replicates (n = 3), error bars represent standard deviation and significance represents Tukey’s multiple comparisons test. **C.** Immunofluorescence is shown for Ishikawa LacZ, PR-A, and PR-B cells under indicated hormone treatments. Individual channels of DAPI (top), PR (middle), and phalloidin (bottom) are shown in grayscale to the left of composite images. Scale bars are 10 µm. **D,F.** Log_2_ growth curves of (**D**) Ishikawa or (**F**) HCI-EC-23 LacZ, PR-A, and PR-B lines grown in estrogenic media treated with DMSO or indicated concentrations of P4 demonstrate P4-mediated growth suppression in PR-expressing lines. Error bars represent standard error of the mean (n = 12 wells). Significance represents two-sided t-test of regression coefficients. **E,G**. Bar plots of normalized growth rate (normalized to vehicle in the same line) calculated from curves in **D** and **F**, respectively. Points represent individual replicates and error bars represent standard deviation. Significance represents two-sided t-tests compared to genotype-matched DMSO controls. All panels show significance as * P < 0.05, ** P < 0.01, *** P < 0.001, and **** P < 0.0001.

We next examined cell growth in E2-containing medium with varying P4 concentrations. In Ishikawa cells, P4 reduced growth in the PR-A and PR-B lines, with the largest dose-dependent growth reduction in the PR-B model, while the LacZ model showed little change (**Figure 1D,E**). HCI-EC-23 PR-B cells also showed a marked dose-dependent reduction in growth, while the PR-A response was more limited, consistent with reduced activity of PR-A relative to PR-B and overall lower expression of PR in this line (**Figure 1F,G**). However, the LacZ expressing Ishikawa and HCI-EC-23 cells showed some growth reduction with 10 µM P4 treatment, indicating a potential for either non-PR mediated growth suppression or activation of a low level of endogenously expressed and undetectable PR in response to higher concentrations of P4. Together, these data show that the inducible, tagged PR EC cell models recapitulate PR activity and growth suppression observed in EC.

### P4 impacts the expression of thousands of genes specifically in PR-expressing cells

To examine P4-induced transcriptional responses, we profiled gene expression by RNA-seq after eight hours of 100 nM P4 or vehicle in the inducible models. Ishikawa PR-A and PR-B expressing cells exhibited a large response to P4 treatment with 577 (333 upregulated, 244 downregulated) and 1,021 (569 upregulated, 452 downregulated) differentially expressed genes (DEGs; FDR < 0.05, P4 vs DMSO), respectively (**Figure 2A and Supplemental Table S2**). In contrast, Ishikawa cells expressing LacZ had only 3 downregulated DEGs, confirming the lack of a robust transcriptional response to P4, consistent with the lack of growth suppression observed. Ishikawa PR-A and PR-B cells had significantly overlapping P4 responses, sharing 257 upregulated (hypergeometric P-value < 4.94E-324) and 198 downregulated DEGs (hypergeometric P-value < 4.94E-324), and only *GATD3A* was discordantly regulated, being downregulated in Ishikawa PR-A and upregulated in PR-B (**Figure 2B,C)**. To test whether genes had significantly differing P4 responses based on isoform, an isoform-by-treatment interaction analysis identified only 42 of the 1,142 P4-responsive genes (3.7%) that had significantly different P4 responses between PR-A and PR-B (interaction FDR < 0.05). Of these, 33 genes had larger response magnitudes in PR-B.

**Figure 2.**
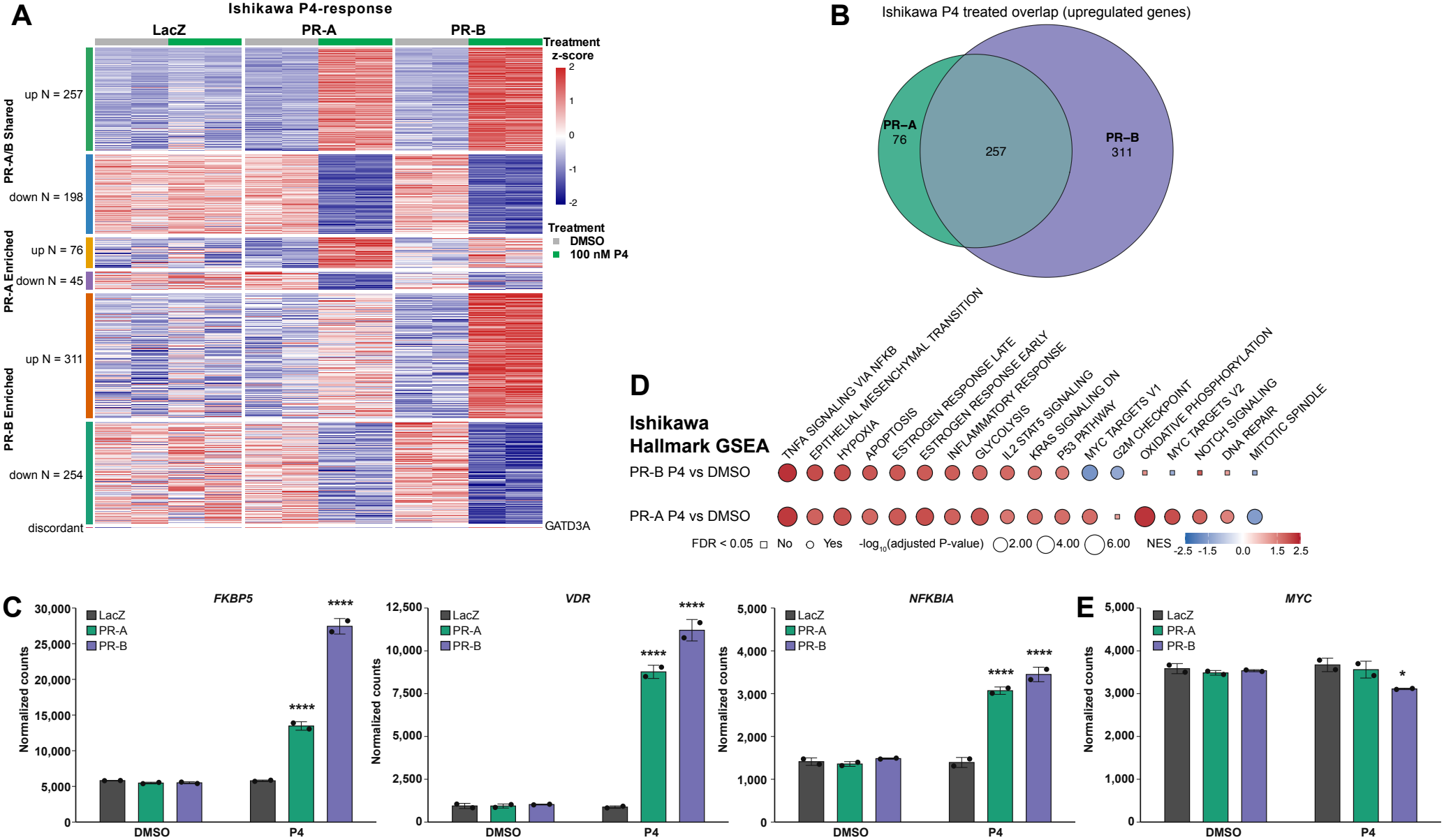
PR-B elicits a broader transcriptional response to progesterone than PR-A in Ishikawa cells. Doxycycline-inducible Ishikawa LacZ, PR-A, and PR-B cells were treated with DMSO or 100 nM progesterone (P4) for 8 hours before RNA-seq. **A.** The heatmap shows differentially expressed genes after P4 treatment in PR-A or PR-B cells, grouped by shared, PR-A-enriched, and PR-B-enriched responses. **B.** Overlap of upregulated differentially expressed genes (DEGs) in PR-A and PR-B cells is shown. **C.** Normalized RNA-seq counts for *VDR*, *FKBP5*, and *NFKBIA* are shown. Points represent individual samples and error bars represent standard deviation. Asterisks indicate significance for P4 versus the corresponding DMSO-treated cell line, based on DESeq2-adjusted P-values. **D.** Hallmark GSEA plot of the P4 response in Ishikawa PR-A and PR-B cells is shown. **E.** Normalized RNA-seq counts for *MYC* are shown, displayed as in **C**. All panels show significance as * P < 0.05 and **** P < 0.0001.

As expected, the PR-A and PR-B P4 responses were enriched for similar hallmark gene sets (**Figure 2D**). Consistent with the suppressed growth phenotype, we observed positive enrichment of apoptosis and p53 pathway hallmark signatures in both PR-A and PR-B P4 responses. However, we did observe a difference between PR-A and PR-B P4 responses with PR-A showing activation of MYC Targets V1 and PR-B showing suppression of MYC Targets V1 along with reduced expression of *MYC* (**Figure 2E**), suggesting a potential role for MYC repression in the enhanced growth suppression in PR-B expressing cells. P4 transcriptional responses from both isoforms were positively enriched for Estrogen Response (Early and Late sets) suggesting the two steroid hormone receptors have at least partially overlapping target gene sets.

HCI-EC-23 inducible models showed similar patterns in P4-responsive gene sets, with more DEGs identified in PR-B than PR-A (**Supplemental Figure S2A,B and Supplemental Table S3**). However, the overall number of P4-responsive genes was less in HCI-EC-23 compared to Ishikawa, with only 102 PR-B P4-upregulated genes, including 40 shared with PR-A (hypergeometric P-value = 8.59E-95; **Supplemental Figure S2B**). Isoform-by-treatment interaction analysis in HCI-EC-23 identified only 5 of the 148 P4-responsive genes (3.4%) as having unique P4 responses between isoforms (interaction FDR < 0.05). HCI-EC-23 cells showed similar responsiveness as Ishikawa cells for several P4-upregulated genes (**Supplemental Figure S2C**) and enriched pathways (**Supplemental Figure S2D**). The overall reduced P4-transcriptional response in HCI-EC-23 models is consistent with lower PR expression levels and lower PRE assay activity, compared to Ishikawa. Together, these data demonstrate a consistent P4/PR response in the EC models, with both PR-A and PR-B activating a common set of genes and pathways that are consistent with the observed growth reduction.

### P4 reduces ER activity and transcriptional response to E2 in PR-expressing endometrial cancer cells

Given that E2 promotes normal endometrial growth while P4 promotes differentiation and inhibits growth, we sought to determine how gene expression is influenced by the combination of E2 and P4 in comparison to single hormone treatments. We first examined the impact of P4 treatment on ER activity utilizing an ERE-luciferase reporter. Treatment with E2 increased ERE reporter activity in both EC models, confirming E2-responsiveness (**Figure 3 A,B**). Ishikawa PR-B expressing cells showed lower E2-responsiveness than either the LacZ control or PR-A expressing cells. P4 alone showed no activation; however, combination treatment reduced the ERE-luciferase signal in both PR-A and PR-B expressing cells, while the LacZ controls retained activity similar to E2 treatment alone. Because PR-B expressing cells showed a larger suppression of ERE activation compared to PR-A, we focused our next analyses to PR-B expressing Ishikawa and HCI-EC-23 cells.

**Figure 3.**
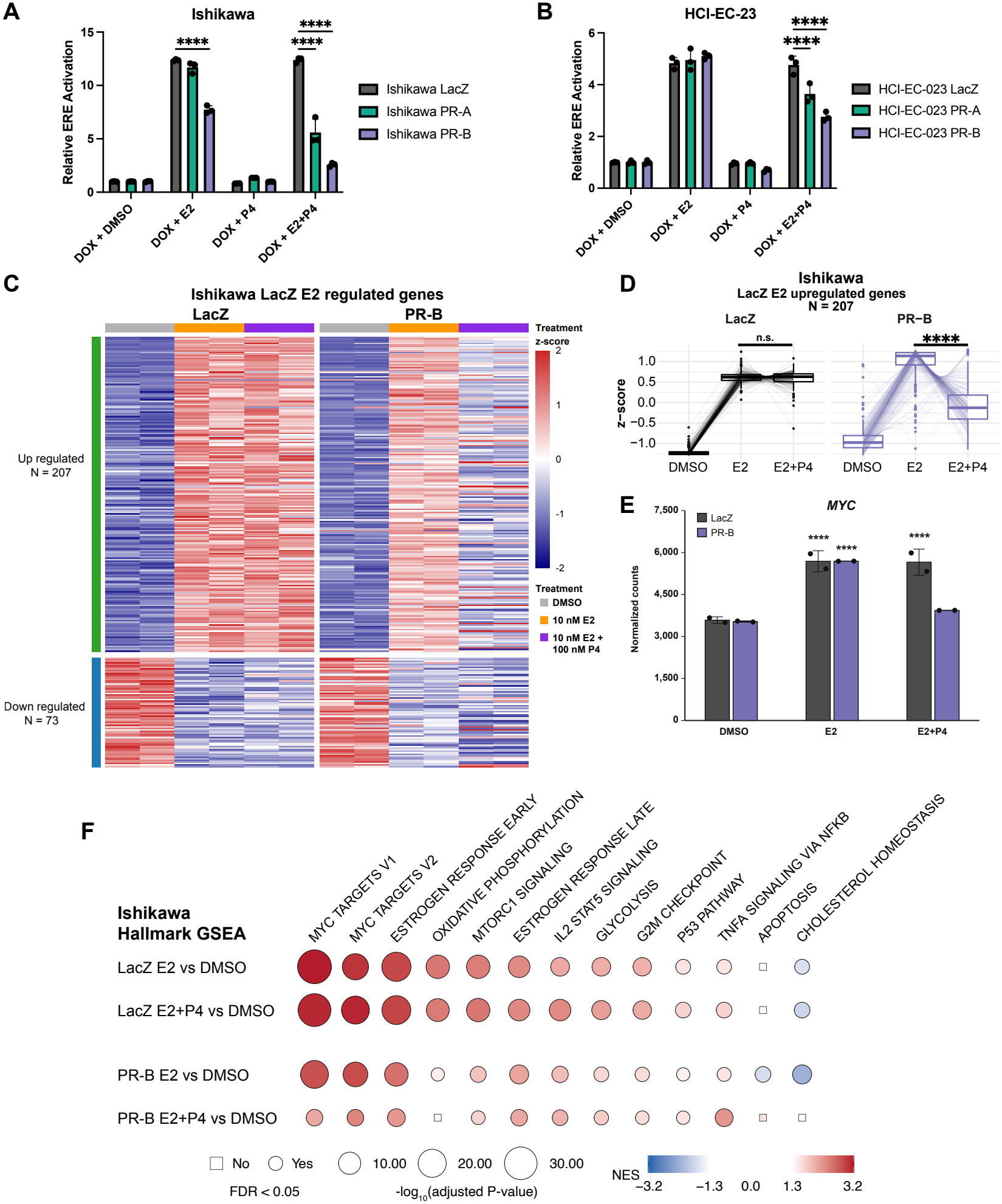
Progesterone attenuates ER activity in PR-expressing cells. **A–B.** Estrogen response element (ERE) reporter activity in doxycycline-treated Ishikawa (**A**) and HCI-EC-23 (**B**) LacZ, PR-A, and PR-B cells is shown for the indicated conditions. Points represent individual replicates and error bars are standard deviation. Significance represents Tukey’s multiple comparisons test. **C.** A heatmap is shown for genes identified as E2-responsive in Ishikawa LacZ cells, displayed across LacZ and PR-B cells under indicated conditions. **D.** Aggregate plot of the 207 E2-upregulated genes from **C** is shown. Connected lines show each gene’s trend captured by within-line z-score across treatments and box plots summarize the gene distributions within a treatment. Statistical significance from Kruskal-Wallis test with Dunn’s pairwise tests. **E.** Normalized RNA-seq counts for *MYC* are shown. Points represent individual samples and error bars represent standard deviation. Asterisks indicate significance for E2 or E2+P4 versus the corresponding Ishikawa DMSO-treated cell line, based on DESeq2-adjusted P-values. **F.** Hallmark GSEA results are shown for E2 versus DMSO and E2+P4 versus DMSO in Ishikawa LacZ and PR-B cells. All panels show significance as **** P < 0.0001 and n.s., not significant.

We performed RNA-seq on LacZ and PR-B expressing cells to determine if this P4-mediated suppression of ER activity is seen genome-wide. In Ishikawa LacZ cells, 207 genes were classified as E2-upregulated and 73 as E2-downregulated (FDR < 0.05, E2 vs DMSO, **Figure 3C and Supplemental Table S2**). The heatmap displayed a clear pattern where LacZ cells retained E2-responsiveness in the combination treatment. PR-B expressing cells showed a similar increase with E2, but a decrease upon combination treatment. To better examine this effect, we plotted within cell line z-scores for the 207 Ishikawa LacZ E2-upregulated genes to quantify the reduction in expression of E2-responsive genes in PR-B cells upon combination treatment (**Figure 3D**). This aggregate expression showed similar activation between E2 and E2+P4 treatments in Ishikawa LacZ cells but was significantly lower with combined treatment than with E2 alone in the PR-B line. The corresponding HCI-EC-23 analysis showed attenuation of its 242 LacZ-defined E2-upregulated genes in PR-B cells (**Supplemental Figure S3A,B and Supplemental Table S3**), in line with findings in Ishikawa cells. Hallmark gene set enrichment analyses further support attenuation of E2 responsiveness in PR-B expressing cells treated with E2+P4, as evidenced by reduced activation of the Estrogen Response Early set (**Figure 3F**). We also found that hallmark MYC Target sets are attenuated in Ishikawa and HCI-EC-23 PR-B expressing cells (**Figure 3F and Supplemental Figure S3D**) in addition to *MYC* being an E2-induced gene in Ishikawa that is suppressed with E2+P4 treatment (**Figure 3E**). In contrast, the P4 transcriptional response shows little attenuation by E2 addition in both Ishikawa and HCI-EC-23 PR-B expressing cells (**Supplemental Figure S3E,F and Supplemental Tables S2,S3**). Taken together with the ERE-luciferase reporter and E2-responsive gene attenuation, these findings suggest an asymmetric interaction in which PR-B/P4 has an antagonistic effect on ER/E2 responses, but not the reverse.

### Combined treatment alters ER occupancy in Ishikawa PR-B cells

In breast cancer, co-activation of ER and PR leads to altered genomic occupancy of ER compared to when ER is activated independently [16, 17]. Given the observed transcriptional attenuation of E2-target genes with E2+P4 treatment in Ishikawa PR-B cells, we profiled the genomic occupancies of ER and PR when treated by their respective ligands independently or in combination. Differential binding analysis of ER ChIP-seq in Ishikawa PR-B cells identified 2,377 sites with reduced ER signal and 1,897 sites with gained ER signal in the combination treatment relative to E2 alone (FDR < 0.05, **Figure 4A,B and Supplemental Table S4**), alongside 4,998 constant sites. A large fraction of ER gained sites (77.4%) overlapped with PR-B bound sites (under P4 or E2+P4 conditions), while ER reduced and constant sites had much lower overlap with PR (8.5% and 16.8%, respectively). Concordantly, ER gained sites were associated with increased occurrence of PREs either alone or co-occurring with an ERE, while the ER constant and ER reduced sites were largely devoid of PREs (**Figure 4C**). We also examined the predicted relative affinity of EREs across these sites based on sequence and found that ER constant sites had higher affinity EREs than sites that showed ER gain or reduction, suggesting that weaker affinity EREs may allow for relocation (**Figure 4D**). Unsurprisingly, predicted PRE affinity was much higher in ER gained sites, consistent with increased occurrence of PREs and PR binding (**Figure 4E**); however, ER constant sites also had higher predicted affinity PREs than the ER reduced sites. These results indicate that PR may be stabilizing ER constant sites compared to reduced sites. Together, our findings suggest that PR is mediating relocation of ER to PR bound sites in the presence of E2 and P4.

**Figure 4.**
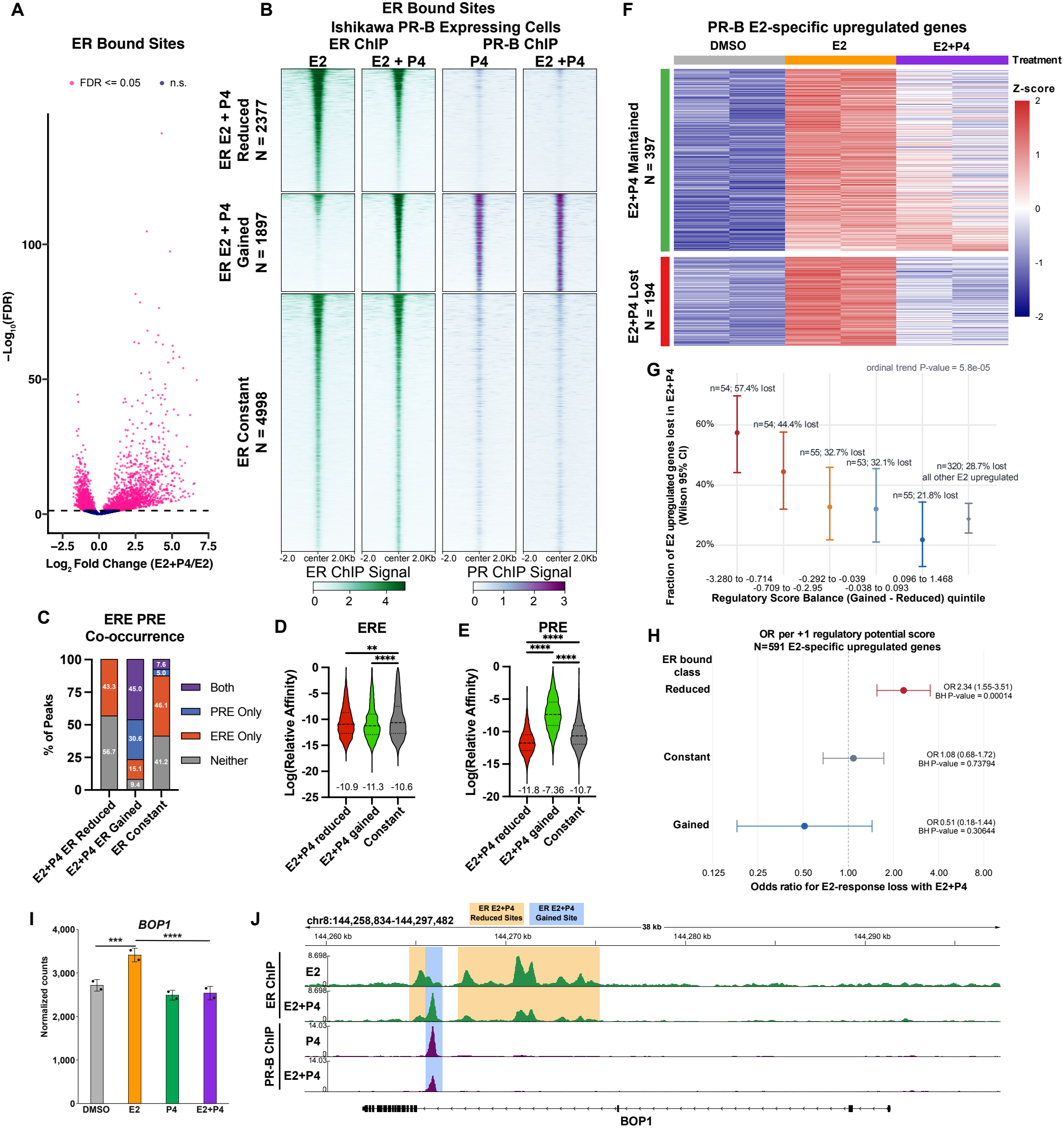
Progesterone alters ER occupancy in PR-B expressing Ishikawa cells and is associated with loss of estrogen-responsive gene expression. **A.** Differential ER occupancy for E2+P4 versus E2 treatment is shown. Each point represents an ER bound site. **B.** ER and PR-B ChIP-seq signal is centered on ER bound sites classified as reduced, gained, or constant in E2+P4 combination treatment compared to E2 alone. **C.** Percentage of sites in each ER occupancy class containing an estrogen response element (ERE), progesterone response element (PRE), both motifs, or neither motif is shown. **D-E.** Distributions of predicted ERE (**D**) and PRE (**E**) motif affinity at reduced, gained, and constant ER bound sites are displayed. Significance represents Kruskal-Wallis test with Dunn’s multiple comparisons test. **F.** Heatmap shows E2-upregulated genes in PR-B cells that were not classified as P4-regulated, grouped by being maintained or lost after E2+P4 treatment. **G.** The fraction of genes with response loss across quintiles of gained-versus-reduced ER-site balance is shown. Error bars represent Wilson 95% confidence intervals and ordinal trend test significance is shown. **H.** Logistic-regression adjusted odds ratios are displayed for E2-upregulated gene loss upon E2+P4 treatment per +1 increase in regulatory score for the indicated ER bound class. Points show OR estimates and intervals depict 95% Wald confidence intervals. Significance represents BH-adjusted P-values of Wald statistics for the coefficients of the multivariable logistic regression model. **I.** Normalized RNA-seq counts for *BOP1*. Points represent individual samples and error bars represent standard deviation. Asterisks indicate significance between indicated conditions based on DESeq2-adjusted P-values. **J.** Browser tracks of ER and PR ChIP-seq signal around the *BOP1* gene. ChIP-seq signal represents averaged replicates. Boxes indicate ER bound site classification as reduced or gained upon E2+P4 treatment. All panels show significance as ** P < 0.01, *** P < 0.001, **** P < 0.0001, and n.s., not significant.

PR ChIP-seq identified 290 reduced, 435 gained, and 5,197 constant sites in E2+P4 treatment relative to P4 alone (**Supplemental Figure S4A,B and Supplemental Table S4**). This shows that, in contrast to ER, PR exhibits much less change in genomic occupancy with differentially bound sites accounting for only 12.2% of all PR bound sites, while differentially bound ER sites account for 46.1% of all ER bound sites. PR constant and reduced sites were enriched for PRE occurrence (**Supplemental Figure S4C**). In contrast, PR gained regions showed an expansion of sites containing only EREs or both EREs and PREs. PR gained sites are poorly bound by ER with E2 alone (15.9% overlap), however, in the presence of both ligands ER and PR signals increase with ER overlapping 60.2% of sites, suggesting that ER and PR cooperate to enable binding. This effect is similar to the E2-priming effect observed by La Greca and colleagues [15]. These data demonstrate an asymmetric relationship between ER and PR binding in combination treatment with ER being widely relocated to PR bound sites and PR retaining binding at most of its target sites.

### Changes in ER occupancy are associated with co-treatment transcriptional responses

We next asked if the differentially occupied ER binding sites are associated with changes in transcriptional response between E2 treatment and the combined E2+P4 treatment. We first defined a set of E2-specific upregulated (FDR < 0.05) genes in Ishikawa PR-B cells that were not regulated by P4, resulting in 591 E2-specific upregulated genes. We next identified which of those genes were differentially expressed (FDR < 0.05) between E2 and E2+P4 conditions and identified 397 that did not significantly change (E2+P4 maintained) and 194 significantly altered (E2+P4 lost) genes (**Figure 4F and Supplemental Table S2**). The reciprocal analysis of P4-specific upregulated genes identified 425 genes that were maintained, 6 that had significantly decreased expression, and 2 that had enhanced expression (**Supplemental Figure S4F and Supplemental Table S2**). The minimal effect on P4 transcription is consistent with E2+P4 co-treatment having a smaller impact on PR genomic occupancy.

We then used Cistrome Beta Minus [59, 60] to assign a regulatory potential score to each E2-specific or P4-specific upregulated gene using ER constant, E2+P4 gained, and E2+P4 reduced sites separately. Regulatory potential scores depend on the number and proximity of ER binding sites to the transcription start site of each gene, which varied across the classes of ER bound sites (**Supplemental Figure S4G**). We first examined if the balance of regulatory potential for ER gained and reduced sites is associated with how the combination treatment impacts E2-specific or P4-specific gene expression levels (see Methods). We found that E2-specific upregulated genes with negative regulatory potential balance (i.e., genes more likely to be regulated by reduced ER bound sites than gained ER bound sites) had significantly lower expression with combination E2+P4 treatment than those with a positive balance (**Figure 4G, Supplemental Figure S4H, and Supplemental Table S4**). While very few P4-specific upregulated genes show a significant decrease in expression upon combination treatment, we did find that a positive ER regulatory potential balance, from gained ER binding in combination treatment, was indicative of better stabilization of expression upon co-treatment. This suggests that gained ER binding reinforces PR/P4 transcriptional activity in the combination treatment (**Supplemental Figure S4I**).

To further test the association between regulatory score of different ER bound site classes and E2-specific upregulated genes maintained or lost in combination treatment, we implemented a logistic regression model and derived adjusted odds ratios for reduced, constant, and gained site regulatory potential scores (**Figure 4H**). Regulatory potential from ER reduced sites was strongly predictive of an E2-specific upregulated gene being lost (OR 2.34, CI:1.55-3.51, adjusted P-value = 0.00014), while regulatory potentials from constant (OR 1.08, CI:0.68-1.72, adjusted P-value = 0.74) or gained (OR 0.51, CI:0.18-1.44, adjusted P-value = 0.31) sites showed a trend in the expected direction but with no statistical association. The E2+P4 lost gene *BOP1* illustrates the impact of reduced ER binding at several nearby sites, despite the gain of ER binding to an adjacent PR bound site (**Figure 4I,J**). These findings support a functional connection between the loss of ER binding upon E2+P4 treatment and the loss of E2-responsiveness in the combination treatment.

### T-47D cells show broader overlap of E2 and P4 transcriptional responses than Ishikawa cells

To compare our endometrial cancer findings to breast cancer where P4 should have a different effect on cells, we phenotypically and molecularly examined T-47D breast cancer cells. In contrast to our EC lines, T-47D cells exhibited increased proliferation upon stimulation with P4 in the context of E2 co-treatment (**Figure 5A,B**). This observation is focused on an initial 36-hour growth phase, after which P4 becomes growth suppressive (data not shown) as reported by others [64, 65]. The opposite effect of P4 on growth of endometrial cancer and breast cancer cells is consistent with population studies on cancer risk [19–22] and suggests that important differences exist in terms of how ER and PR are working together in these cancer types.

**Figure 5.**
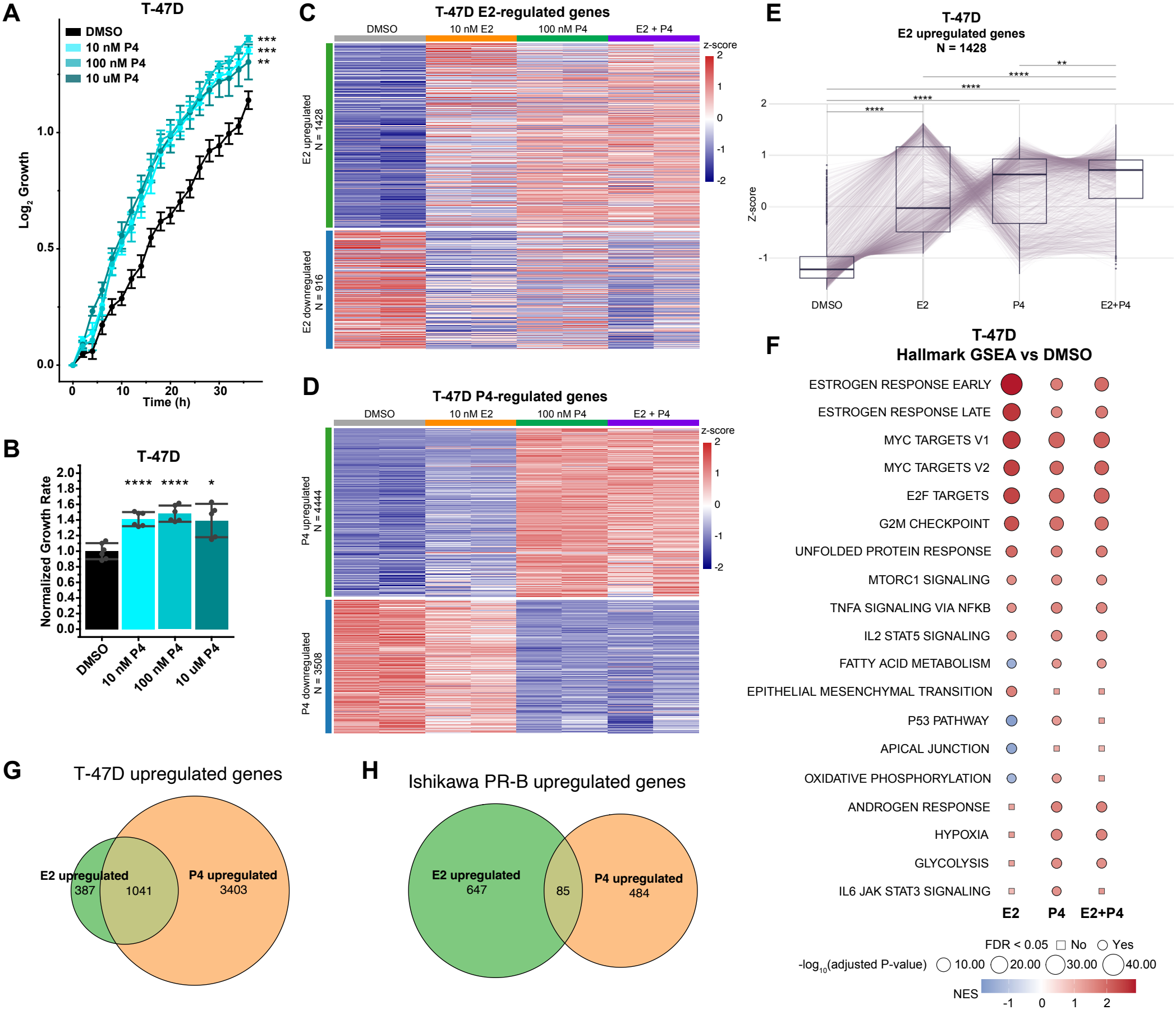
T-47D cells show increased growth with progesterone and similar gene expression responses to E2 and P4. **A.** Log_2_ growth curves for T-47D cells grown in estrogenic conditions treated with DMSO or indicated P4 concentrations demonstrate P4-mediated proliferation. Error bars represent standard error of the mean (n = 5-6 wells). Significance represents two-sided t-test of regression coefficients. **B.** Growth rates are calculated from the curves in **A** and normalized to DMSO. Points represent individual replicates and error bars represent standard deviation (n = 5-6 wells). Significance represents two-sided t-tests compared to DMSO. **C.** The heatmap shows genes identified as responsive to E2. **D.** The heatmap shows genes identified as responsive to P4. **E.** Aggregate plot of the T-47D E2-upregulated genes shows expression trends across the four treatments. Lines trace individual gene z-scores, and box plots summarize their distributions. **F.** Hallmark GSEA plot is shown across the E2, P4, and E2+P4 treatments compared to DMSO. **G–H.** Overlap of E2- and P4-upregulated genes in T-47D (**G**) and Ishikawa PR-B (**H**) cells is shown. All panels show significance as * P < 0.05, ** P < 0.01, *** P < 0.001, **** P < 0.0001.

To explore the molecular effects of E2 and P4, we performed RNA-seq in T-47D analogously to our experiments in the EC models. T-47D RNA-seq analysis identified 1,428 E2-upregulated, 916 E2-downregulated, 4,444 P4-upregulated, and 3,508 P4-downregulated genes (**Figure 5C,D and Supplemental Table S5**). In T-47D cells, we noticed a pattern where 72.9% of E2-upregulated genes were also upregulated by P4 (**Figure 5G**). Aggregate plots across treatments revealed two major patterns that contrast with our findings in the EC models (**Figure 5E**). First, the combination treatment enhances, rather than suppresses, many E2-upregulated genes. Second, P4 alone is also sufficient to upregulate many E2-upregulated genes to a higher degree than E2 alone. To further refine the similarities between E2 and P4 responses in T-47D cells, we classified E2-upregulated genes as E2-specific (N = 244), shared with stronger E2 effects (N = 67, FDR < 0.05 E2 vs P4), shared with stronger P4 effects (N = 687, FDR < 0.05 E2 vs P4), shared with no significant difference between E2 and P4 treatment (N = 287), and discordantly regulated (E2-upregulated and P4-downregulated, N = 143) (**Supplemental Figure S5A and Supplemental Table S5**). The breakdown of genes shows that most E2-responsive genes are more responsive to P4 treatment than E2 treatment. When focused solely on E2-specific upregulated genes, we observe attenuation in the combination treatment (**Supplemental Figure S5B**), similar to the effect in Ishikawa and HCI-EC-23.

Hallmark pathway analyses further demonstrated the overlapping E2 and P4 responses and identified consistent pathways upregulated by E2 and P4 individually and in combination. This includes MYC Targets, Estrogen Response Early and Late, E2F Targets, and G2M Checkpoint, which match the observed increased growth phenotype (**Figure 5F**). The high degree of co-regulation by E2 and P4 in T-47D (72.9% of E2-upregulated genes) stands in stark contrast to only 11.6% of E2-upregulated genes in the Ishikawa PR-B cells also being upregulated by P4 (**Figure 5G,H**). Hallmark gene set enrichment analysis identified similar growth promoting responses to E2 in Ishikawa PR-B and T-47D, while the responses to P4 between the two lines diverged (**Supplemental Figure S5C,D**). For example, T-47D showed positive enrichment of MYC Targets in response to P4, while Ishikawa PR-B showed negative enrichment along with positive enrichment of Apoptosis signatures. Together, these data suggest that E2 responses between Ishikawa and T-47D are similar and promote growth, while the P4 responses are distinct and reflect the decreased growth in Ishikawa cells and increased growth in T-47D cells.

### PR genomic binding differs between T-47D and Ishikawa PR-B cells

It has been well established that T-47D cells show genomic relocalization of ER to PR bound sites upon PR activation [16, 17]. However, these prior experiments differed in whether hormone-depleted media was used, which PR ligand was utilized for treatment, and how long treatment occurred, which precludes direct comparison with the data in EC cells. Therefore, we performed ChIP-seq for ER and PR in T-47D using the same conditions as Ishikawa PR-B. We found dramatic changes to ER occupancy between E2 and E2+P4 treatment, with 14,581 ER bound sites classified as reduced, 16,744 classified as gained, and only 4,517 classified as constant (**Figure 6A and Supplemental Table S6**). The increased magnitude of effect of P4 on ER genomic binding in T-47D may be due to increased PR expression relative to the Ishikawa models (**Figure 1A**). Similar to the binding patterns observed in Ishikawa cells, we found that 61.3% of sites with gained ER binding in combination treatment overlapped PR bound sites (either P4 or E2+P4 bound), while only 17.4% of ER constant and 8.8% of ER reduced sites overlapped PR bound sites. Presence of EREs and PREs within the ER bound classes did differ between Ishikawa and T-47D. ER reduced sites were highly enriched for EREs only, while ER gained sites exhibited larger proportions of PRE only or ERE+PRE co-occurrence in both cell lines; however, T-47D constant sites exhibited larger proportions of PRE only and ERE+PRE co-occurrence than Ishikawa (**Figure 4C, Supplemental Figure S6A**). Despite the large shift in ER bound sites with combination treatment in T-47D cells, we found a larger overlap between E2/ER bound sites and P4/PR (40.8% of P4/PR bound sites, **Figure 6C**) in T-47D cells than in Ishikawa PR-B cells (20.0% of P4/PR bound sites, **Figure 6D**), consistent with the increased overlap in transcriptional response (**Figure 5G,H**).

**Figure 6.**
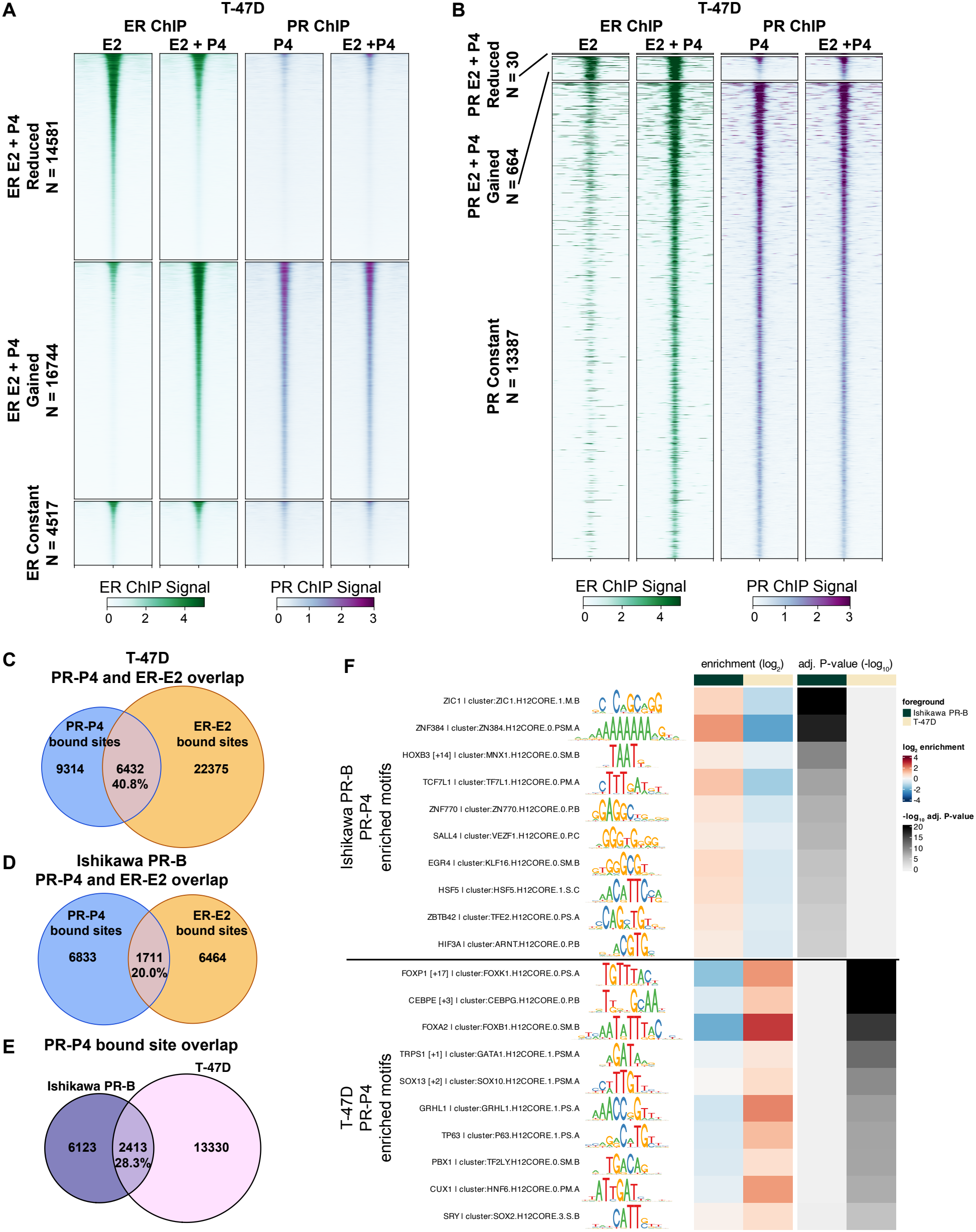
ER and PR binding landscapes differ between T-47D and Ishikawa PR-B cells. **A-B.** ER and PR ChIP-seq signal in T-47D cells is shown, centered on sites classified by their change after combined hormone treatment: (**A**) ER sites reduced, gained, or constant in E2+P4 relative to E2; and (**B**) PR sites reduced, gained, or constant in E2+P4 relative to P4. **C-D.** Genomic overlap is shown between P4-induced PR bound sites and E2-induced ER bound sites in T-47D (**C**) and Ishikawa PR-B (**D**) cells. The overlaps are shown as a percentage of PR peaks. **E.** Genomic overlap of P4-associated PR peaks between Ishikawa PR-B and T-47D cells is shown. **F.** Heatmap of differentially enriched motifs for non-overlapping PR bound sites between Ishikawa PR-B and T-47D from (**E**). The top motif from each motif cluster is shown, with [+N] indicating the number of additional motifs in the cluster identified as significant within the top motifs displayed. The top 10 significant motif clusters enriched in either line are shown.

Similar to the PR binding pattern in Ishikawa PR-B, we see relatively few changes in PR occupancy between P4 and E2+P4 treatments of T-47D cells, with 30 PR bound sites classified as reduced, 664 classified as gained, and 13,387 classified as constant (**Figure 6B and Supplemental Table S6**). The gained PR bound sites with combination treatment had extensive overlap with ER binding (97.14% and 100% with ER E2 bound sites or ER E2+P4 bound sites, respectively). Similar ERE and PRE occurrence and predicted affinities were found in the PR bound site classes in T-47D as in Ishikawa PR-B cells, with the exception that gained PR bound sites in T-47D have more ERE matches with higher predicted affinities consistent with the high overlap with ER bound sites (**Supplemental Figures S4C-E and S6D-F**). This suggests that the gained PR bound sites in T-47D may be pre-established ER bound sites.

Progesterone causes opposite growth effects in T-47D and Ishikawa cells, but the underlying interactions between ER and PR appear similar. This indicates that differences in where ER and PR bind and not how they impact each other is causing the disparate phenotype. Therefore, we further analyzed the cell-type specificity of ER and PR genomic binding. It is well appreciated that ER exhibits cell-type-specific binding between endometrial and breast cancers, likely through differing chromatin accessibility and interacting partners [66–70]. Consistent with those previous studies, we found a 33% overlap between ER bound sites in Ishikawa and T-47D cells with either E2 treatment alone or in combination with P4. Similarly, PR binding was found to be different between the two lines, with only 28.3% of the PR P4 bound sites being shared (**Figure 6E**), suggesting that differential genomic occupancy may drive the phenotypic differences between models.

To identify factors that may contribute to cell-type-specific binding of PR, we analyzed differentially enriched motifs for the sites uniquely bound by PR in Ishikawa and T-47D cells (**Figure 6F**). Consistent with previous studies connecting FOXA1 and PR in breast cancer [16, 17, 71], we identified FOX motifs as the top enriched motifs in T-47D cells over Ishikawa. We also identified GATA motifs as being enriched in T-47D cells, indicating that PR might be impacted by GATA3, an important factor in establishing ER binding in breast cancer cells [72–74]. The full ERE motif was also enriched in T-47D cells consistent with the high degree of overlap between ER and PR binding (**Supplemental Figure S6G**). In contrast, we identified enrichment for HOX family motifs along with several zinc finger and Krüppel-like families of motifs in the Ishikawa PR bound sites, suggesting that members of these transcription factor families may participate in PR binding site selection in Ishikawa cells. We did identify the full PRE as enriched in Ishikawa over T-47D, suggesting that PR may be more reliant on direct high affinity binding in Ishikawa compared to T-47D, although the full PRE was the top motif identified in each cell line independently. Overall, our findings suggest that PR genomic binding is controlled by different factors in breast and endometrial cancer cells, leading to disparate phenotypic outcomes and relationships with ER.

## Discussion

ER and PR play opposite roles in the normal endometrium in which ER promotes growth and PR causes differentiation and growth inhibition [1, 2]. This same relationship applies in EC where the balance is shifted towards ER activity during tumor initiation and progression through unopposed estrogen exposure and eventual PR loss, while PR activation with progestins is an important treatment strategy [1, 4, 7–12]. While this phenotypic relationship has been recognized for decades, the molecular details of ER and PR opposition remain unknown. In addition, the relationship between ER and PR is not always antagonistic, as breast cancer risk is increased with progestin treatment, opposite the effect in EC, and breast cancer cells increase growth when treated with progesterone [1, 19–24]. The goal of our study was to determine the molecular causes of E2 and P4 antagonism in EC by studying how ER and PR influence each other’s ability to bind the genome and regulate gene expression.

We were unable to identify EC cells with detectable levels of both ER and PR; therefore, we created derivatives of the ER-expressing Ishikawa and HCI-EC-23 lines with inducible expression of PR. Both endometrial lines showed P4-responsive transcription and reduced growth specifically when PR was expressed, with larger responses seen with the PR-B isoform, supporting the role of P4 and PR as tumor suppressive in EC. The models also demonstrated suppressed E2-induced ERE reporter activity and attenuated E2-induced gene expression when PR was activated at the same time. The attenuation of the E2 response could be caused by several mechanisms including indirect effects where PR affects the expression of a gene important in E2-induced transcription or direct effects where PR either changes ER genomic binding or the cofactors recruited to ER bound sites. To tease apart these hypotheses, we profiled ER and PR genomic occupancy in the Ishikawa PR-B line, which demonstrated the most robust transcriptional effects. This analysis revealed a direct effect of PR on ER genomic binding in which ER is relocalized leading to sites that are reduced or gained in E2+P4 conditions compared to E2 alone. ER gained sites had a high prevalence of PR occupancy and PRE motifs. The relocalization of ER appears to lead to transcriptional consequences, whereby ER binding site loss is associated with a loss of E2-induced transcription when PR is also active in the combination treatment. In contrast, gained ER bound sites appear to reinforce the P4/PR transcriptional response under combination treatment compared to P4 treatment alone.

Overall, the data support a compelling model of genomic antagonism where PR transcriptionally antagonizes ER by recruiting ER towards its genomic binding sites and away from typical ER bound sites (**Figure 7**). The mechanism underlying ER recruitment to PR sites remains unknown but could include direct interaction between ER and PR via heterodimerization or tethering through higher-order complexes, or indirect mechanisms such as assisted loading [75] where PR increases accessibility at its binding sites enabling ER to bind the same sites. Mohammed and colleagues [16] used RIME to find that ER and PR can be simultaneously bound to chromatin in breast cancer cells, suggesting a potential direct interaction between ER and PR. However, heterodimerization seems unlikely based on the low prevalence (less than 2%) of a combination motif with close spacing between the half sites. La Greca and colleagues [15] identified E2-primed PR binding sites and a potential role for PAX2 at these sites in EC cells, indicating that the ER and PR genomic interactions may also involve assisted loading and changes to chromatin accessibility, although a simple increase in PR expression can’t be ruled out. Further experiments will be needed to fully understand how PR is altering ER genomic binding.

**Figure 7.**
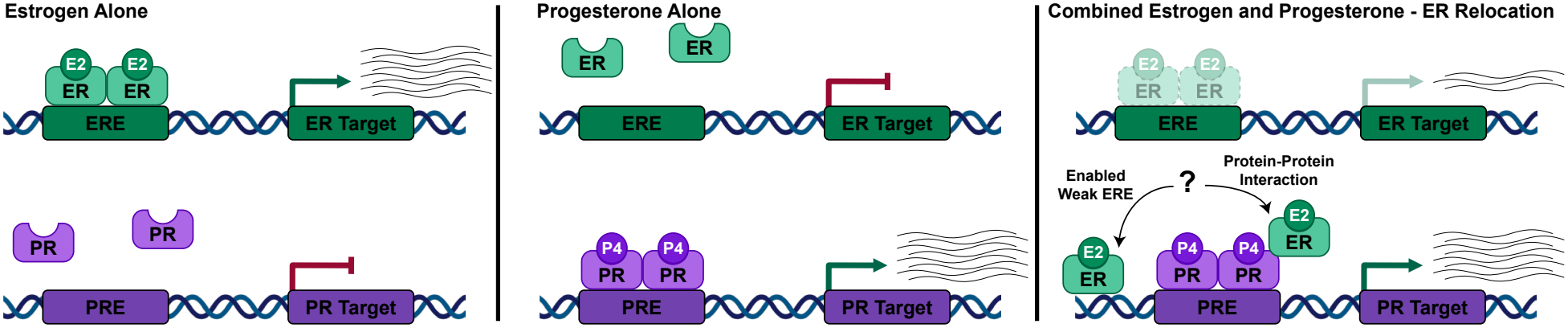
Model of ER and PR interaction in EC. E2 or P4 treatment alone allows for expression of largely distinct transcriptional programs mediated by ER and PR, respectively. Upon combined treatment, ER is relocated from ER bound sites to PR bound sites leading to attenuation of E2-induced transcriptional responses. The mechanism whereby ER is relocated remains unresolved. Binding at weak EREs and protein-protein interactions between ER and PR are illustrated as possible mechanisms among several alternatives.

The comparison of the Ishikawa inducible models to the T-47D breast cancer line highlighted similar mechanisms and cell-type-specific differences. Our experiments agree with previous reports in breast cancer models [16–18] where co-treatment with P4 appears to alter E2 responses through an overall similar mechanism as EC cells in which ER shifts away from its binding sites and towards PR bound sites. This observation raises the question of how ER and PR joint activity leads to disparate phenotypic outcomes despite the same underlying molecular interactions. The answer likely lies in where PR binds in the genome and how much it intrinsically overlaps with ER/E2 genomic binding sites. T-47D showed a large overlap of joint E2- and P4-regulated genes and a higher degree of overlap for ER/E2 and PR/P4 genomic occupancy compared to the EC models, indicating that the binding sites and target genes are much more similar between ER and PR in breast cancer cells. We also found that genomic occupancy of PR is largely non-overlapping between Ishikawa and T-47D. It’s unclear why PR binds to different sites in breast and endometrial cancer cells, but it is likely driven by the presence of different pioneer factors and chromatin accessibility patterns. Consistent with this concept, we found enrichment of FOX and GATA motifs in the PR/P4 bound sites in T-47D, suggesting that known important factors for ER genomic binding, FOXA1 and GATA3 [72–74], may influence PR binding and lead to the higher degree of overlap between ER and PR in breast cancer. In contrast, we identified enrichment for HOX, Krüppel-like, and several zinc-finger transcription factor motifs at the PR/P4 bound sites unique to Ishikawa cells; however, the identities and role(s) of specific factors remain unknown. Unlike in breast cancer, PR enriched motifs differ from ER enriched motifs (SOX, TCF/LEF, and ETS) in EC models [68]. Future identification of the factors that control PR genomic binding site choice in EC could lead to improved patient care by identifying which patients are likely to exhibit an anti-growth response when treated with progestins.

While this study shows that PR attenuates ER activity in EC and controls ER genomic targeting, there are limitations that should be considered. Because we were unable to identify EC cell lines that express both ER and PR, we generated inducible models that forced expression of PR-A or PR-B. This allowed us to study the effects of P4 in isolation from E2 treatment, since PR expression generally relies on ER activity; however, this isolation does not reflect the physiologic relationship between ER and PR. Under this experimental setup, we also separated the effects of PR-A and PR-B, but endometrial epithelial and EC cells often express both isoforms concurrently [6, 76], which could impact ER in different ways. For the majority of our studies, we used 10 nM E2 and 100 nM P4, which we and others have used previously (10 nM E2 [13, 15, 17, 18, 25, 37, 66–68]; 100 nM P4 [16, 32, 62, 77, 78]) and reflect differences in K_d_ for their receptors [79, 80]; however, the dose differences could contribute to PR’s control over ER activity and genomic binding. While our molecular analyses were focused on short term treatments to capture mostly direct effects, we may be missing long term treatment effects that are more reflective of patient therapy. We hope that our findings motivate future studies into the regulatory crosstalk between ER and PR in estrogen driven EC.

## Acknowledgements

This research was supported by an IMPACT award from the Department of Defense’s Peer Reviewed Cancer Research Program (CA220524) to J.G., a Program Project Grant from National Institutes of Health (NIH)/National Cancer Institute (NCI) (P01CA278735) to K.K.L. and J.G., NIH/National Human Genome Research Institute (NHGRI) Ruth L. Kirschstein National Research Service Award (T32 HG008962) to C.M.R., and the Huntsman Cancer Institute, including the Breast and Gynecological Cancer Center. Research reported in this publication utilized the High-Throughput Genomics Shared Resource at the University of Utah and was supported by NIH/NCI award P30 CA042014. The University of Utah Health Science’s Molecular Discovery & Screening and Cell Imaging Cores were also utilized for this study. We thank members of the Gertz lab and our collaborators for their insightful comments and suggestions.

## Contributions

The project was conceptualized by C.M.R. and J.G. Methodology was designed by C.M.R., R.M., N.K., J.M.V., J.T.P., and J.G. Investigation was performed by C.M.R., R.M., and N.K. Formal analysis was performed by C.M.R., J.M.V., J.T.P., and J.G. Research was supervised by J.G. and M.A.P. The original draft was written by C.M.R. and J.G.; all authors reviewed and edited the manuscript. J.G., K.K.L., K.A.M., K.W.T., C.R.H., and M.A.P. acquired the funding.

