## Supplemental Figures and Table S1 for "Progesterone receptor reprograms estrogen signaling in endometrial cancer through altered genomic binding"

### Supplemental Table S1 and Supplemental Figures

#### Progesterone receptor reprograms estrogen signaling in endometrial cancer through altered genomic binding


Craig M. Rush[1], Remae Mackamul[1], Noel Kitchen[1], Jeffery M. Vahrenkamp[1], Jacob T. Polaski[1], Christy R. Hagan[2], Kristina W. Thiel[3], Kathryn A. Maurer[4], Kimberly K. Leslie[5], Miles A. Pufall[6], and Jason Gertz[1,*]

Affiliations:

[1]Department of Oncological Sciences, Huntsman Cancer Institute, University of Utah, Salt Lake City, UT, USA

[2]Department of Biochemistry and Molecular Biology, University of Kansas Medical Center, Kansas City, KS, USA

[3]Department of Obstetrics and Gynecology, Holden Comprehensive Cancer Center, University of Iowa, Iowa City, IA, USA

[4]Department of Obstetrics and Gynecology, University of Utah, Salt Lake City, UT, USA

[5]Division of Molecular Medicine, Departments of Internal Medicine and Obstetrics and Gynecology, University of New Mexico Comprehensive Cancer Center, University of New Mexico Health Sciences Center, Albuquerque, NM, USA

[6]Department of Biochemistry and Molecular Biology, Holden Comprehensive Cancer Center, University of Iowa, Iowa City, IA, USA

*Lead contact: jay.gertz@hci.utah.edu


Additional Supplemental Files:

| | |
|---|---|
| **Supplemental Table S2.** | Differentially expressed genes following hormone treatments in Ishikawa cells. |
| **Supplemental Table S3.** | Differentially expressed genes following hormone treatments in HCI-EC-23 cells. |
| **Supplemental Table S4.** | Differential ER or PR bound site occupancy in single hormone vs combined hormone treatments in Ishikawa PR-B cells and ER bound site class regulatory potentials. |
| **Supplemental Table S5.** | Differentially expressed genes following hormone treatments in T-47D cells. |
| **Supplemental Table S6.** | Differential ER or PR bound site occupancy in single hormone vs combined hormone treatments in T-47D cells. |

#### Supplemental Table S1. Oligonucleotides and Primers

| Oligonucleotide Name | Oligo Sequence (5’ to 3’) |
| --- | --- |
| PRB_pMet165Ile_SDM_F | CCCCGCTCATCAGCCGGTCCG |
| PRB_pMet165Ile_SDM_R | ACAACACCCGCTGGGTGG |
| hPR-A_gibson_plenti_F | TAGTGGATCCAGTGTGGTGGAATTCATGAGCCGGTCCGGGTGC |
| hPR-A_gibson_plenti_R | ACCTTCGAACCGCGGGCCCTCTAGAGCCTTTTTATGAAAGAGAAGGGGTTTCACC |
| hPR-B_gibson_plenti_F | TAGTGGATCCAGTGTGGTGGAATTCATGACTGAGCTGAAGGCAAAG |
| hPR-B_gibson_plenti_R | ACCTTCGAACCGCGGGCCCTCTAGAGCCTTTTTATGAAAGAGAAGGGGTTTC |
| ERE_sense<br>Restriction overhangs underlined; ERE in bold italics | CGCGGA***AGGTCACCGTGACCT***GCGGA***AGGTCACCGTGACCT***GCGGA***AGGTCACCGTGACCT***GCGGA***AGGTCACCGTGACCT***A |
| ERE_antisense<br>Restriction overhangs underlined; ERE in bold italics | AGCTT***AGGTCACGGTGACCT***TCCGC***AGGTCACGGTGACCT***TCCGC***AGGTCACGGTGACCT***TCCGC***AGGTCACGGTGACCT***TCCGCGGTAC |
| PRE_sense<br>Restriction overhangs underlined; PRE in bold italics | CGCGGA***GGGACATTCTGTCCC***GCGGA***GGGACATTCTGTCCC***GCGGA***GGGACATTCTGTCCC***GCGGA***GGGACATTCTGTCCC***A |
| PRE_antisense<br>Restriction overhangs underlined; PRE in bold italics | AGCTT***GGGACAGAATGTCCC***TCCGC***GGGACAGAATGTCCC***TCCGC***GGGACAGAATGTCCC***TCCGC***GGGACAGAATGTCCC***TCCGCGGTAC |
| PGL4.23_F1 | CAAAATAGGCTGTCCCCAGT |
| PGL4.23_R1 | AGGATCTTTTGCAGCCCTTT |
| Mycoplasma_F pool | CGCCTGAGTAGTACGT**W**CGC |
| | TGCCTG**R**GTAGTACATTCGC |
| | CGCCTGAGTAGTATGCTCGC |
| | CGCCTGGGTAGTACATTCGC |
| Mycoplasma_R pool | GCGGTGTGTACAA**R**ACCCGA |
| | GCGGTGTGTACAAACCCCGA |
| Base ambiguities | R = equimolar mix of G/A; W = equimolar mix of T/A |

### Supplemental Figure S1.

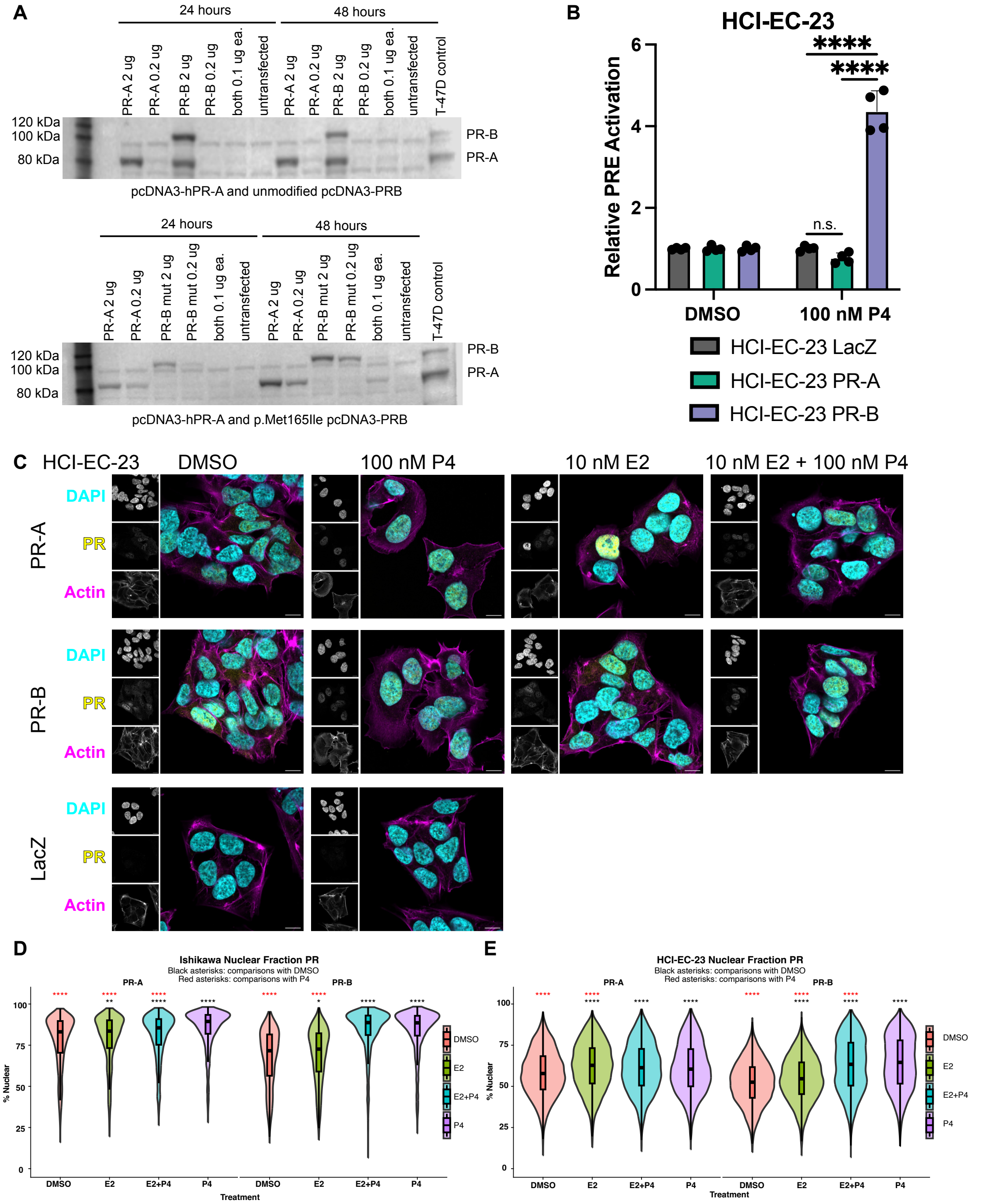


**Supplemental Figure S1. PR isoform expression, transcriptional activity, and localization in inducible models (related to Figure 1). A.** Representative western blots of transiently transfected HCI-EC-23 cells are shown. pcDNA3-hPR-A produces PR-A, whereas unmodified pcDNA3-PRB produces both PR-B and PR-A (top). Substitution of the PR-A initiator methionine (p.Met165Ile, respective to PR-B) in pcDNA3-PRB yields PR-B-specific expression (bottom). Untransfected cells and T-47D cells are shown as controls for PR expression. **B.** Progesterone response element (PRE) reporter activity in HCI-EC-23 LacZ, PR-A, and PR-B cells following DMSO or P4 treatment is shown. Bars show the mean and points are individual replicates (n = 4). Error bars show standard deviation and significance represents Tukey’s multiple comparisons test. **C.** Representative immunofluorescence images of HCI-EC-23 PR-A, PR-B, and LacZ cells under the indicated hormone treatments are shown. Individual DAPI, PR, and actin channels are shown in grayscale beside composite images, in which DAPI, PR, and actin are pseudocolored. Scale bar is 10 µm. **D-E.** Distributions of the nuclear fraction of PR signal in Ishikawa (**D**) and HCI-EC-23 (**E**) PR-A and PR-B cells under the indicated treatments are displayed. PR-A shows largely nuclear localization regardless of treatment, while PR-B’s nuclear localization is P4 dependent. Black asterisks indicate comparisons with DMSO; red asterisks indicate comparisons with P4 using Wilcoxon rank-sum test. All panels show significance as * $P < 0.05$, ** $P < 0.01$, **** $P < 0.0001$, and n.s., not significant.

### Supplemental Figure S2.

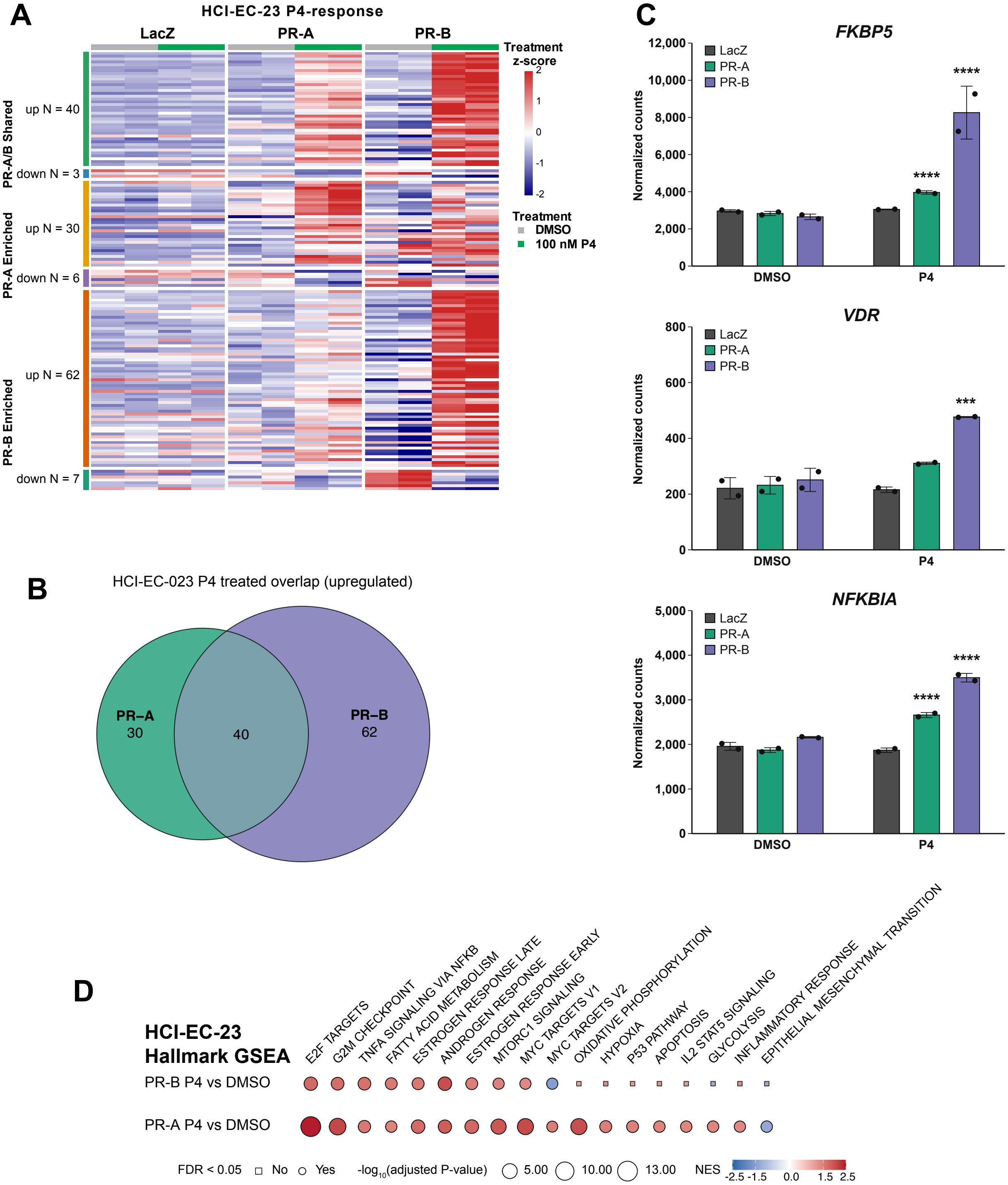



**Supplemental Figure S2. Progesterone-responsive transcription in HCI-EC-23 PR-A and PR-B cells (related to Figure 2).** Doxycycline-inducible HCI-EC-23 LacZ, PR-A, and PR-B cells were treated with DMSO or 100 nM P4 for 8 hours before RNA-seq. **A.** Heatmap of genes differentially expressed after P4 treatment in PR-A or PR-B cells is shown. **B.** Overlap of P4-upregulated genes in HCI-EC-23 PR-A and PR-B cells is shown. **C.** Normalized RNA-seq counts for *VDR*, *FKBP5*, and *NFKBIA* are displayed. Points represent individual samples and error bars represent standard deviation. Asterisks indicate significance for P4 versus the corresponding DMSO-treated cell line, based on DESeq2-adjusted P-values. **D.** Hallmark GSEA plot of the P4 response in HCI-EC-23 PR-A and PR-B cells is shown. All panels show significance as *** $P < 0.001$ and **** $P < 0.0001$.

### Supplemental Figure S3.

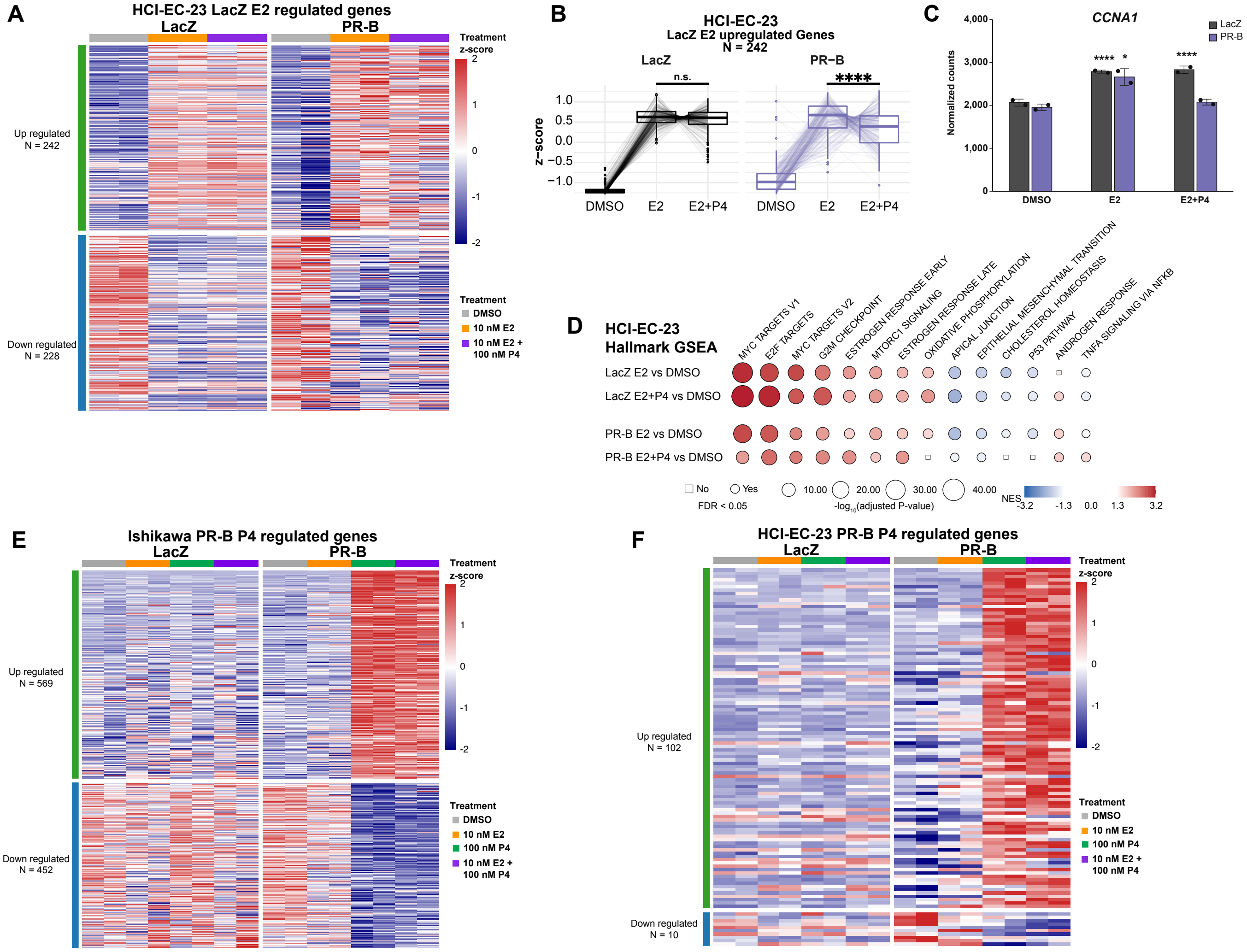


**Supplemental Figure S3. Estrogen-responsive transcription and the PR-B progesterone response in Ishikawa and HCI-EC-23 cells (related to Figure 3). A.** Heatmap of genes identified as E2-responsive in HCI-EC-23 LacZ cells is displayed across LacZ and PR-B cells under indicated treatments. **B.** Aggregate plot of LacZ E2-upregulated genes across the same treatments is shown. Connected lines show each gene’s trend in within-line z-score and box plots summarize the gene distributions. Statistical significance represents Kruskal-Wallis test with Dunn’s pairwise tests. **C.** Normalized counts for *CCNA1* in HCI-EC-23 cells are displayed. Points represent individual samples and error bars represent standard deviation. Asterisks indicate significance based on DESeq2-adjusted P-values. **D.** Hallmark GSEA plot for E2 versus DMSO and E2+P4 versus DMSO in HCI-EC-23 LacZ and PR-B cells is shown. **E–F.** Heatmaps of genes identified as P4-responsive in Ishikawa (**E**) or HCI-EC-23 (**F**) PR-B expressing cells are displayed across respective LacZ and PR-B lines with the indicated treatments. All panels show significance as * $P < 0.05$, **** $P < 0.0001$, and n.s., not significant.

### Supplemental Figure S4.

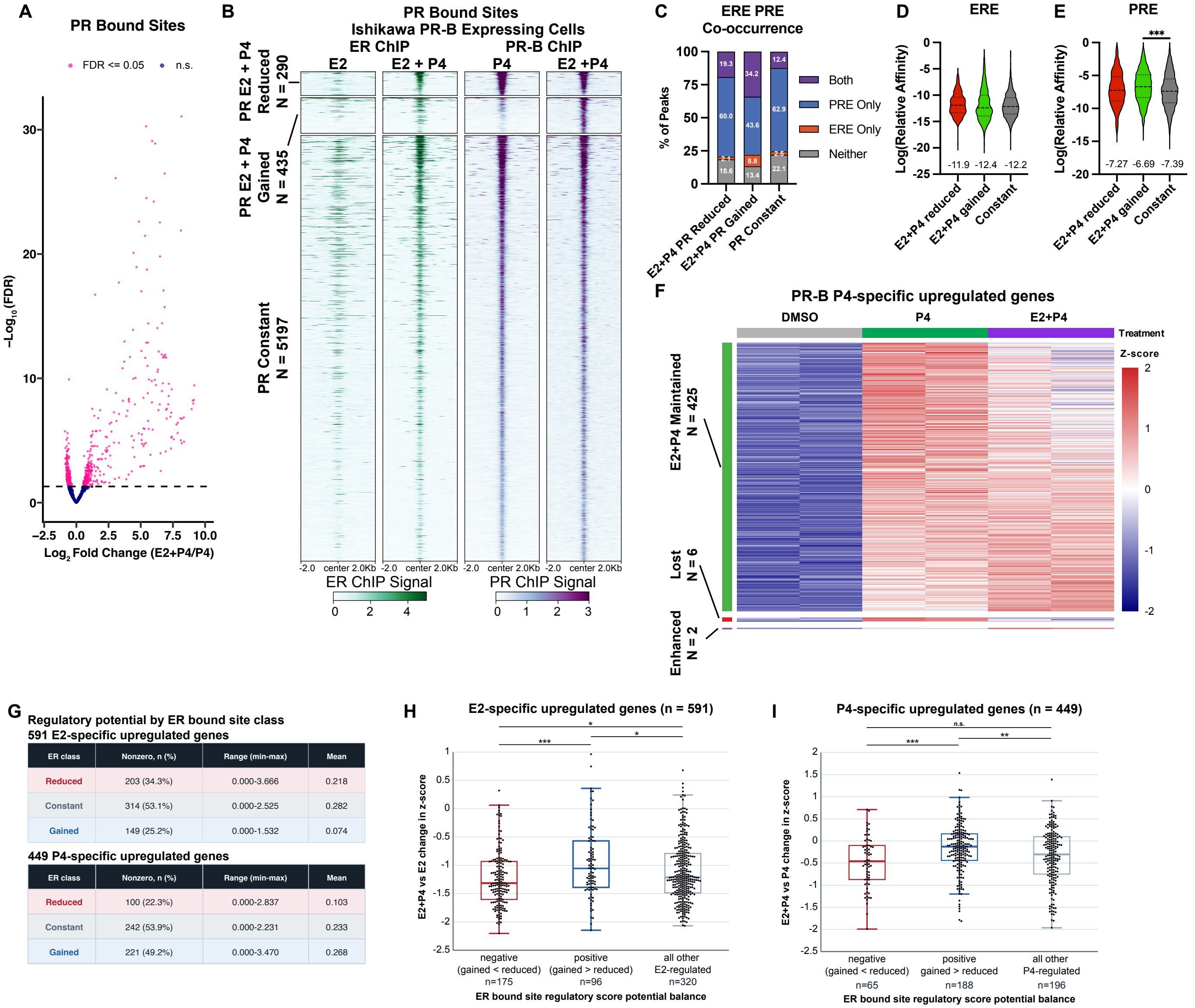



**G**

**Regulatory potential by ER bound site class**

**591 E2-specific upregulated genes**

| ER class | Nonzero, n (%) | Range (min-max) | Mean |
| --- | --- | --- | --- |
| **Reduced** | 203 (34.3%) | 0.000-3.666 | 0.218 |
| **Constant** | 314 (53.1%) | 0.000-2.525 | 0.282 |
| **Gained** | 149 (25.2%) | 0.000-1.532 | 0.074 |

**449 P4-specific upregulated genes**

| ER class | Nonzero, n (%) | Range (min-max) | Mean |
| --- | --- | --- | --- |
| **Reduced** | 100 (22.3%) | 0.000-2.837 | 0.103 |
| **Constant** | 242 (53.9%) | 0.000-2.231 | 0.233 |
| **Gained** | 221 (49.2%) | 0.000-3.470 | 0.268 |

**Supplemental Figure S4. PR occupancy and motif features after combined E2 and P4 treatment in PR-B expressing Ishikawa cells (related to Figure 4).** **A.** Differential PR-B occupancy in combination E2+P4 versus P4 treatment alone is displayed. Each point represents a PR bound site. **B.** ER and PR-B ChIP-seq signal are shown centered on PR sites classified as reduced, gained, or constant in combination E2+P4 treatment compared to P4 treatment alone. **C.** The percentage of sites in each PR occupancy class containing an ERE, PRE, both motifs, or neither motif is displayed. **D,E.** Distributions of predicted ERE (**D**) and PRE (**E**) motif affinity at reduced, gained, and constant PR sites are shown. Significance was determined using Kruskal-Wallis test with Dunn’s multiple comparisons test. **F.** Heatmap of P4-upregulated genes in PR-B cells that were not classified as E2-regulated, grouped by whether their P4 response was maintained, lost, or enhanced under combined E2+P4 treatment. 16 P4-upregulated genes were omitted from the heatmap with FDR of NA in the E2+P4-vs-P4 DESeq2 contrast. **G.** Summary of regulatory potentials for E2-specific or P4-specific upregulated genes by ER bound site class are shown. The number of E2-specific and P4-specific upregulated genes with non-zero regulatory potentials for each ER bound site class are displayed along with the range and mean. **H,I.** Box plots of change in z-score in combination treatment (from E2 or P4 alone, respectively) for E2-specific (**H**) or P4-specific (**I**) upregulated genes categorized by ER bound site regulatory score balance (gained – reduced) are shown. Statistical significance represents Kruskal-Wallis test with Dunn’s pairwise tests. All panels show significance as * $P < 0.05$, ** $P < 0.01$, *** $P < 0.001$, and n.s., not significant.

### Supplemental Figure S5.

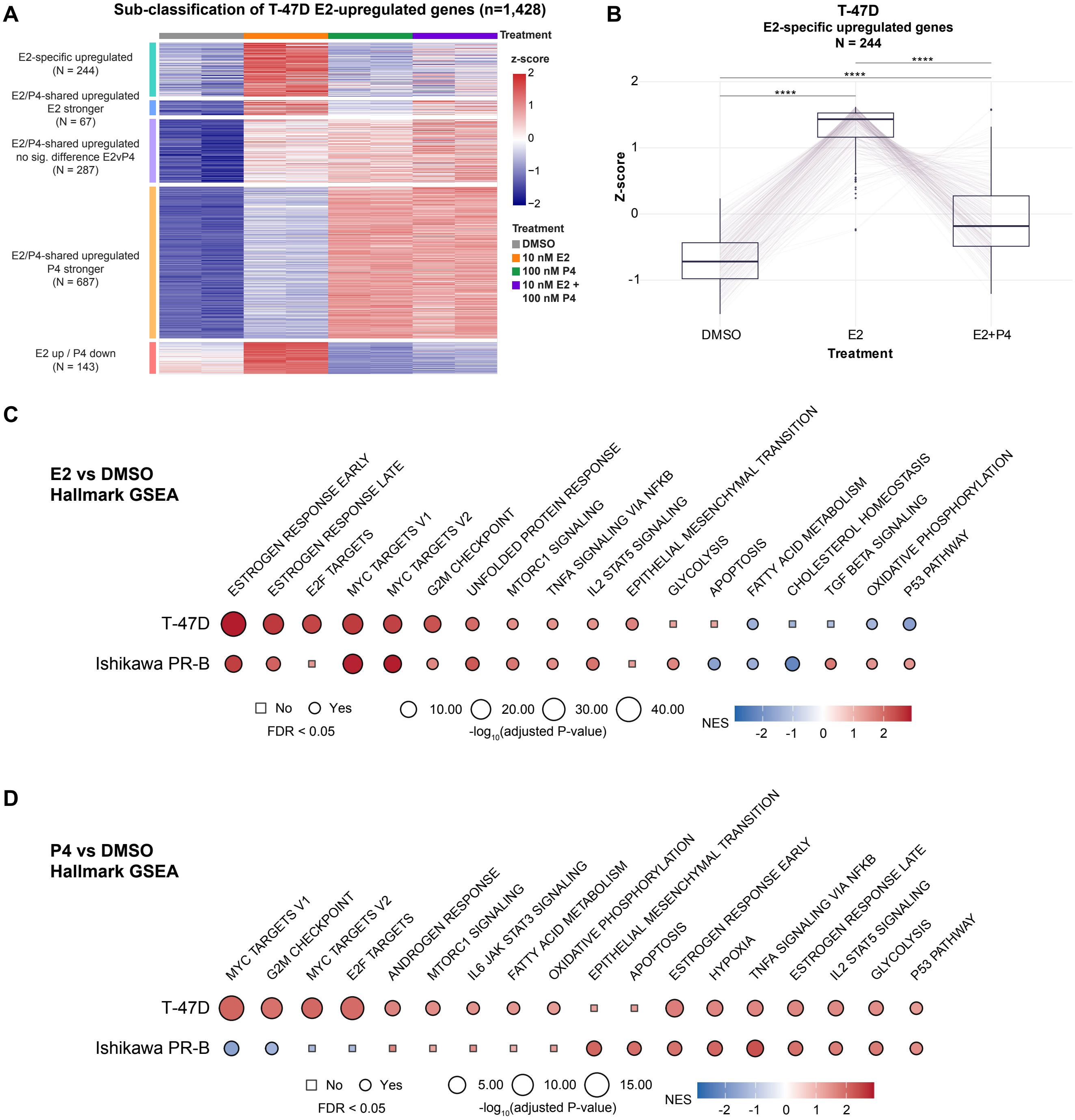



**Supplemental Figure S5. T-47D E2-upregulated genes are largely co-regulated by P4 treatment. A.** Heatmap of T-47D E2-upregulated genes is shown separated into categories defining joint regulation by P4. **B.** Aggregate plot shows trends in gene expression across treatments for E2-specific upregulated genes. Lines connect individual genes and box plots summarize genes for each treatment. Statistical significance is determined using Kruskal-Wallis test with Dunn’s pairwise tests. **C-D.** Hallmark GSEA plots are shown for (**C**) E2 vs DMSO and (**D**) P4 vs DMSO treatments in T-47D and Ishikawa PR-B. All panels show significance as **** $P < 0.0001$.

### Supplemental Figure S6.

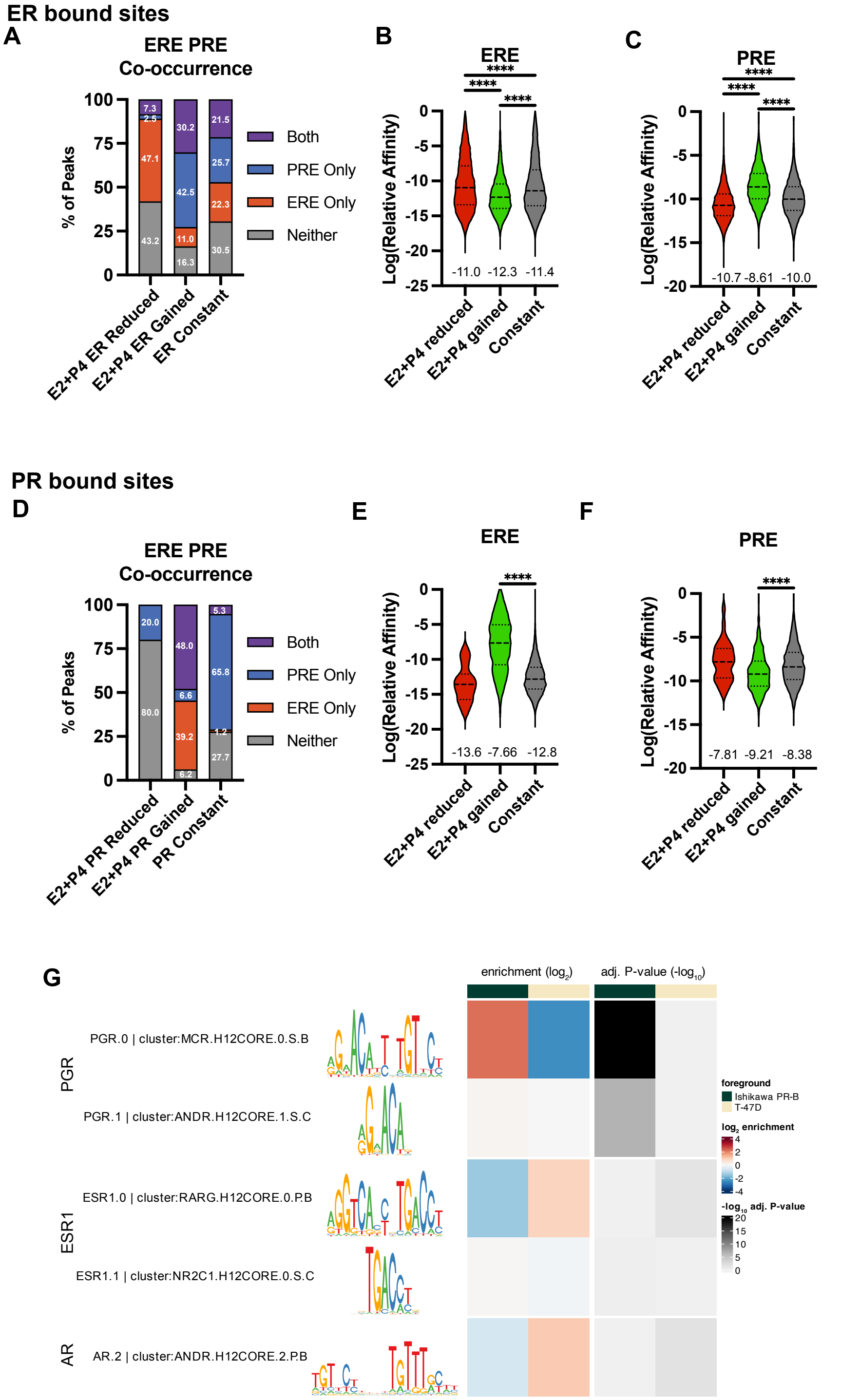



**Supplemental Figure S6. Motif features of differential ER and PR sites in T-47D cells and differences in motifs between Ishikawa and T-47D PR bound sites (related to Figure 6). A-C.** Sequence features of ER sites classified as reduced, gained, or constant in combination E2+P4 treatment relative to E2 alone are shown. **A.** Percentage of sites containing an ERE, progesterone response element (PRE), both motifs, or neither is displayed. **B-C.** Distributions of predicted ERE (**B**) and PRE (**C**) motif affinity are shown across the different classes of ER bound site. Significance was determined using Kruskal-Wallis test with Dunn’s multiple comparisons test. **D-F.** Corresponding analyses for PR sites classified as reduced, gained, or constant in E2+P4 relative to P4: (**D**) ERE/PRE co-occurrence, (**E**) predicted ERE affinity, and (**F**) predicted PRE affinity. **G.** Heatmap displays differential enrichment of steroid hormone receptor motifs in non-overlapping T-47D and Ishikawa PR-B P4-treated PR bound sites. All panels show significance as **** $P < 0.0001$.
